# A miR-375–*timeless* axis links dietary restriction to lifespan and health span enhancement

**DOI:** 10.64898/2026.12.11.772801

**Authors:** Amit Kumar, Manish Pandey, Majid Ali, Shreyasi Mitra, Neelima Byahut, K.S. Gayathri, Alagu Manickavelu, Elezebeth Mathews, Geetanjali Chawla

**Affiliations:** RNA Biology Laboratory, Department of Life Sciences, School of Natural Sciences, Shiv Nadar Institution of Eminence, Uttar Pradesh-201314, India; Department of Genomic Science, Central University of Kerala, Kasargod, Kerala, India; Department of Public Health Sciences, Central University of Kerala, Kasargod, Kerala, India

**Keywords:** miR-375, timeless, circadian, Clock, depression

## Abstract

Dietary restriction (DR) extends healthspan and delays age-related disease, yet the molecular mediators linking nutrient status to longevity remain unclear. MicroRNAs have emerged as key regulators of metabolic adaptation to DR. Here, we identify miR-375 as a conserved effector of DR-dependent lifespan regulation. miR-375 levels increase with age but are suppressed under DR in *Drosophila*. Using adult-specific overexpression, functional inhibition, loss-of-function mutants, and metabolomic analysis, we show that miR-375 modulates lifespan by targeting the circadian gene *timeless* and influencing metabolic pathways under DR. Inhibition of miR-375 or fat body–specific overexpression of *timeless* extends lifespan under ad libitum conditions, indicating that miR-375 negatively regulates longevity. Notably, circulating miR-375 levels decrease in prediabetic individuals undergoing caloric restriction before detectable physiological changes occur. These findings establish a conserved miR-375–*timeless* axis linking diet to lifespan and identify miR-375 as a potential biomarker for tracking the effect of DR/CR in prediabetes.

## Introduction

Dietary restriction (DR), defined as reduced nutrient intake without malnutrition, is an evolutionarily conserved intervention that extends lifespan and delays the onset of age-associated diseases across diverse species^1^. From invertebrates to mammals, DR elicits a coordinated remodeling of metabolic, endocrine, and stress-response pathways that collectively promote organismal resilience and longevity. Despite extensive characterization of nutrient-sensing pathways such as insulin/IGF signaling and the TOR pathway, a fundamental question remains unresolved: how are systemic dietary cues translated into precise, tissue-specific gene regulatory programs that ultimately determine lifespan?

Central to this process is the ability of the organisms to dynamically reprogram gene expression in response to dietary cues, thereby optimizing energy utilization and maintaining cellular homeostasis during aging. MicroRNAs (miRNAs), a class of small noncoding RNAs, have emerged as key post-transcriptional regulators of gene expression, fine-tuning diverse biological processes, including metabolism, stress responses, and aging^2, 3, 4^. Increasing evidence suggests that miRNAs act as critical mediators of DR-induced physiological changes by modulating metabolic pathways and signaling networks^3^. However, the identity of specific miRNAs that causally regulate DR-dependent lifespan extension, and the mechanisms through which they operate, remain poorly defined.

A growing body of work also highlights the interplay between metabolic regulation and circadian rhythms in determining organismal longevity^5^. Circadian clocks coordinate daily oscillations in gene expression, metabolism, and behavior, and disruption of circadian regulation has been linked to accelerated aging and metabolic dysfunction^6, 7^. Conversely, dietary interventions such as DR can influence circadian gene expression, suggesting a bidirectional relationship between nutrient sensing and circadian machinery. Yet the molecular mechanisms that integrate dietary signals with circadian regulation in aging remain poorly understood.

Our small RNA-seq analysis identified miR-375 as one of the miRNAs upregulated with age and downregulated with dietary restriction. In this study, we validate and characterize miR-375 as a key regulator of DR-dependent lifespan extension in *Drosophila*. miR-375 is one of the most abundant miRNAs in mammalian pancreatic β cells and is detectable in blood and has been proposed as a biomarker for both Type 1 Diabetes and Type 2 Diabetes^8^. We demonstrate that miR-375 is suppressed under DR conditions, positioning it as a diet-responsive modulator of longevity. We also find that miR-375 levels are modulated by high-fat and high-sugar diets. Using genetic, molecular, and metabolomic approaches, we show that miR-375 acts by targeting the core circadian gene timeless, thereby linking dietary inputs to the circadian regulation of lifespan. Furthermore, we provide evidence for the functional conservation of miR-375: its seed sequence is identical between flies and humans, and circulating miR-375 levels are reduced in prediabetic individuals undergoing caloric restriction before detectable physiological changes occur. Together, our findings uncover a conserved miR-375-t*imeless* regulatory axis that integrates dietary signals with circadian and metabolic pathways to control aging and suggest that miR-375 may serve as an early biomarker for monitoring the efficacy of dietary restriction.

## Results

### *miR-375* is a dose-dependent modulator of DR-dependent lifespan extension

Diet influences metabolic reprogramming by regulating miRNAs ^9^. To determine whether dietary components regulate miR-375, we examined its expression in diet- and genetically induced obesity models^10, 11^. Diets that have excess fat or excess sugar cause obesity in humans, rodents, and fruit flies ^10^. We extracted total RNA from wild-type *Canton-S* flies fed a high-sugar diet (HSD) or a high-fat diet (HFD) for 20 days and performed quantitative RT-PCR. Feeding flies an HSD or an HFD led to a 1.7-fold and 1.5-fold increase in miR-375 levels **(Fig. 1a)**. We also examined miR-375 levels in mutants of *sphingosine kinase 2* and *Brummer* lipase (*sk2* and *bmm)*, two genetically predisposed obesity models^12, 13, 14^. Compared to wild-type controls, 2–3-day-old *bmm* mutant flies expressed significantly higher levels (1.9-fold increase) of miR-375 **(Fig. 1b)**.

**Fig. 1.**
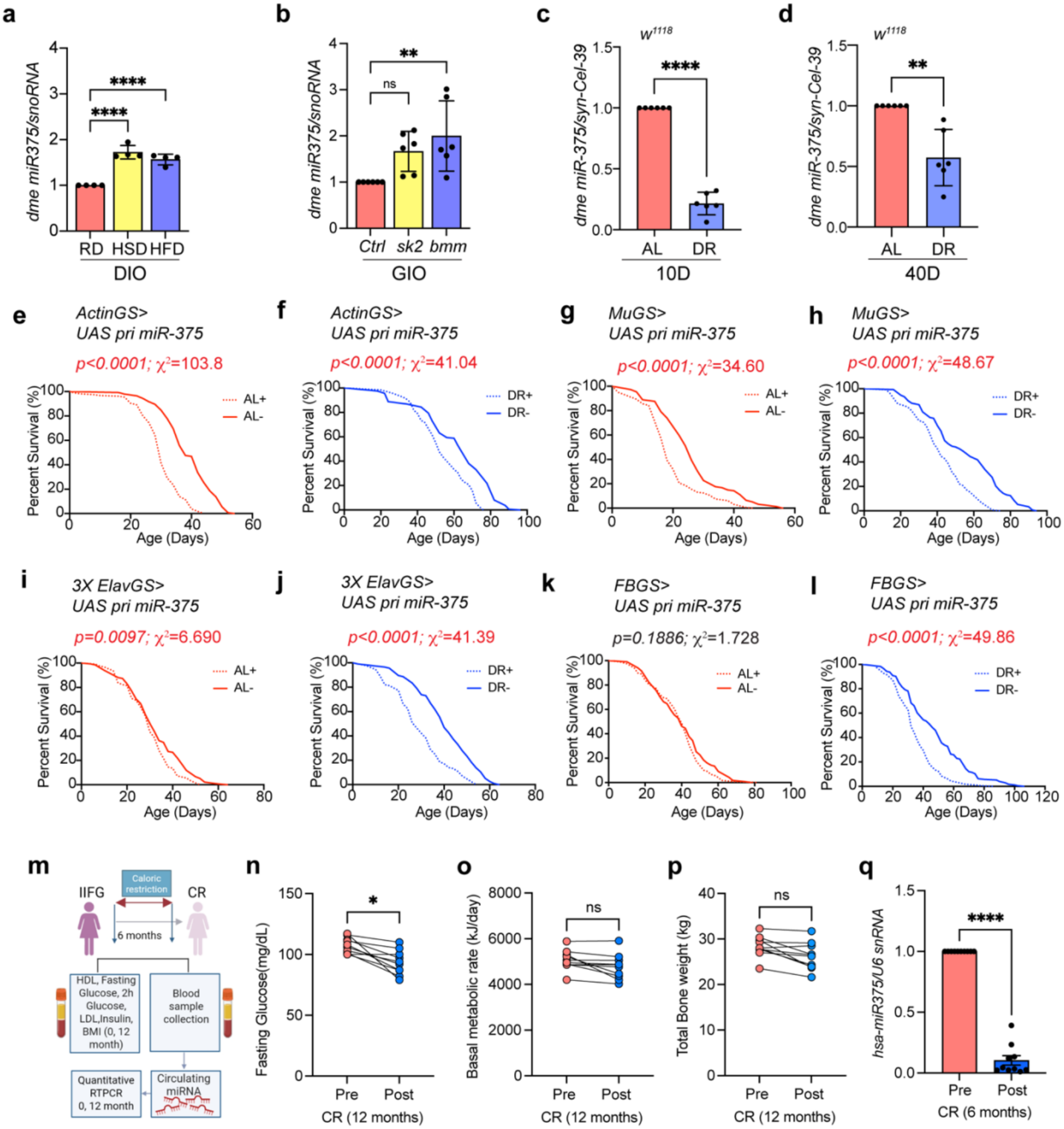
miR-375 regulates dietary restriction-dependent lifespan extension and serves as a potential early biomarker for tracking the effect of dietary restriction. **(a)** miR-375 levels increase in diet-induced obesity models (DIO). Quantitative RT-PCR analysis of *Drosophila* miR-375-3p in wild-type flies that were fed a regular diet (RD) (pink bar), high-sugar diet (HSD)(yellow bar), and high-fat diet (HFD)(purple bar) for 20 days. miR-375-3p levels increase upon exposure to HSD and HFD. (b) miR-375 levels increase in genetically induced obesity (GIO) models such as *bmm* (Purple). Quantitative RT-PCR analysis of *Drosophila* miR-375-3p in *sk2* and *bmm* mutants indicates a statistically significant increase in *bmm,* and no difference was observed in sk2 mutants (yellow bar). (**a, b**) Expression levels were normalized to *SnorR442*. Error bars represent mean ± ± SD (n = 3), and the p-value was calculated using one-way ANOVA with Bonferroni correction. For each biological replicate (n = 3), two technical replicates were analyzed. **c, d** Quantitative RT-PCR of miR-375 in wild-type (*w^1118^*) flies that were fed *Ad libitum* (AL) (Red bar) or DR diet (blue bar) for 10 days (**c**) or 40 days (**d**). The levels of miR-375 decrease upon exposure to DR. Expression levels were normalized to an exogenous miRNA, *Cel-miR-39*. **c, d** Error bars represent mean ± SD, and the p-value was calculated using an unpaired t-test with Welch’s correction and is noted in the bar graph. *p<0.05, **p<0.01 and ^ns^ p>0.05. (**e–f**) Inducible whole-body overexpression of miR-375 in adulthood reduces lifespan in both AL and DR conditions (Compare red and blue dotted lines with red and blue solid lines). Survival analysis of *Actin GS> UAS pri-miR-375* in the presence of RU-486 (dotted red or blue lines) or absence of RU-486 (red or blue solid lines) of flies that were fed an AL (red) or DR (blue) diet (see Table S4 for number of flies and median and maximum lifespan). Compared with control (-RU-486) flies, miR-375 overexpressors showed a significantly reduced lifespan under both AL and DR conditions. (**g–h**) Overexpression of miR-375 in flies in adult muscle tissue (*MuGS> UAS pri-miR-375)* led to a significant decrease in survivability. The p-values and ꭓ^2^-values indicate that lifespan decreases more under DR conditions. (**i–j**) Conditional adult-specific ectopic overexpression of miR-375 in neurons reduces lifespan under DR conditions. *3X ElavGS >UAS pri miR-375* flies display a significantly reduced lifespan in the presence of RU-486 under DR conditions (dotted blue line). (**k–l**) Conditional adult-specific ectopic overexpression of miR-375 in adult fat tissue reduces lifespan under DR conditions. *FBGS>UAS pri miR-375* displayed a significantly dampened DR-dependent increase in lifespan in the presence of RU-486 (blue dotted line) (see Table for number of flies and median and maximum lifespan). For statistical comparison of survival curves, p values and ꭓ^2^ values were calculated with the log-rank test. (**m**) Schematic for the prospective randomized controlled trial experiment. Blood parameters of individuals with Isolated impaired fasting glucose (IIFG)/Pre-intervention and those who practiced caloric restriction (CR)/post-intervention for 12 months were recorded. In a parallel experiment, circulating miRNAs were purified for quantitative RT-PCR at 6 months post-CR. (**n–p**) Pre-intervention (Pre-CR) and post-intervention (Post-CR) measurements in participants completing the calorie restriction protocol (n=10) for (**n**) fasting glucose (mg/dL), (**o**) basic metabolic rate (BMR; kcal/day), and (**p**) body weight (kg). Connected circles represent individual paired participant trajectories from baseline to post-intervention. Each line connects an individual participant’s paired baseline and post-intervention values. Within-group comparisons were evaluated using two-tailed paired *t*-tests, with *p*-values adjusted for multiple comparisons across all 22 varying clinical parameters using the two-stage linear step-up False Discovery Rate (FDR) procedure of Benjamini, Krieger, and Yekutieli (*Q* = 5%; discovery threshold *p* < 0.0043 or *q* < 0.05); ns, not statistically significant after FDR adjustment (*q* > 0.05). Only one difference (fasting glucose) was significant between the pre- and post-intervention groups among the 18 metabolic parameters associated with Diabetes (BMR, Fasting glucose, 30-minute glucose, 2-hour glucose, LDL, Total cholesterol, triglycerides, HDL, LDL, VLDL, Insulin PP, fasting insulin, weight, waist circumference, hip circumference, BMI, fat percentage, muscle mass, and total bone weight). (**q**) Quantitative RT-PCR for miR-375 indicates a statistically significant difference between the pre- and post-CR groups as early as 6 months. Statistical comparisons in panel (**q**) were conducted with a t-test with Welch’s correction. Data shown are as mean ± SEM, n=10(****P<0.0001). Genotypes of strains used in this figure (**a–d**) *w^1118^;* (**b**) *sk2: y w[67c23]; P{y[+mDint2] w[BR.E.BR]=SUPor-P}Sk2[KG05894] ry[506] ;* (**b**) *bmm: [1] w[67c23]; P{y[+mDint2] w[+mC]=EPgy2}bmm[EY06577];* (**e–f**) *ActinGS> UAS pri miR-375: w[*]; P{Act5C(-FRT)GAL4.Switch.PR}255B; P{y[+t7.7] w[+mC]=UAS-mir-375.S}attP2/+ ;* (**g–h**) *MuGS>UAS pri miR-375: P{y[+t7.7] w[+mC]=UAS-mir-375.S}attP2/+;* (**i–j**) *3X ElavGS >UAS Pri-miR-375: P{elav-Switch.O}GS-1A / +; P{elav-Switch.O}GS-3A, P{elav-Switch.O} GSG301/ P{y[+t7.7] miR-375: P{y[+t7.7] w[+mC]=UAS-mir-375.S}attP2/+;* (**i–j**) *3X ElavGS >UAS Pri-miR-375: P{elav-Switch.O}GS-1A / +; P{elav-Switch.O}GS-3A, P{elav-Switch.O} GSG301/ P{y[+t7.7] w[+mC]=UAS-mir-375.S}attP2;* (**k–l**) *FBGS >UAS pri-miR-375: w^1118^; P {w [+mW.hs]=Switch1}106/+; P{y[+t7.7] w[+mC]=UAS-mir-375.S}attP2}/+.*

To examine age- and DR-dependent changes in miR-375 in *Drosophila*, we collected wild-type (*w^1118^*) flies and aged them on *Ad libitum* (AL) and DR diets for 10 and 40 days, respectively. We extracted total RNA from whole flies and performed real-time PCR analysis. A significant reduction in miR-375-3p (miR-375) (4.65-fold decrease in 10 days and 1.74-fold decrease in 40 days) was observed under DR conditions (**Fig. 1c, d**). To test whether miR-375 decline was required for lifespan extension under DR, we measured the survival of fruit flies that ectopically expressed miR-375 in adult tissues. Gene switch Gal4 drivers were used for overexpressing miR-375 ubiquitously (*Actin GS*), in adult neurons (*3X Elav GS*), in the adult fat body (*BL 8151* also referred to as *S_1_06*), or in adult skeletal muscle (*BL59937*) **(Fig. 1e–l and S1a–h)**. Ubiquitous and muscle-specific overexpression of miR-375 resulted in 20 ± 1.4 % and 27 ± 5.4 % decreases in median lifespan in the AL diet, respectively, and an 18.2 ± 7.5% and 22 ± 5.6 % decrease in median lifespan in the DR diet, respectively (**Fig. 1e–h and S1a–d**) (**Table S1**). Thus, this miRNA played DR-independent roles in these two tissues, as lifespan decreased significantly under both diets. Adult neuron-specific and adult fat tissue-specific overexpression of miR-375 led to a greater decrease in lifespan on the DR diet, with 27 ± 3.5% and 20 ± 14% decreases in median lifespan, and 11 ± 6.5% and 17.4 ± 2% decreases in maximum lifespan, respectively. Analysis of another *UAS pri-miR-375* line also indicated a greater reduction in lifespan upon DR as compared to AL diet **(Fig. 4h, S4 and Table S7)**.

To confirm whether the DR phenotype was not due to the genetic background of the fly stocks used to prepare the experimental strains or RU-486 treatment, the survival of the background strains (*UAS pri-miR-125/+ and MuGS/+*) was measured under AL and DR conditions, while *3X ElavGS/+*, *Actin GS/+* and *TiGS/+* have been reported in previously published studies **(Fig. S1i–p and Table S8)**^3, 15, 16^. Thus, indicating that miR-375 functioned as a modulator of DR pathways in the adult fat tissue and adult neurons **(Fig. 1i-l and S1e–h) (Table S4)**.

### MiR-375 is a potential early biomarker for tracking the effect of diet in prediabetes

MiRNAs are emerging as minimally invasive diagnostic and prognostic biomarkers for several diseases, including T2DM. In addition to therapy-based approaches (Metformin), lifestyle interventions, including exercise and a healthy diet, have been widely advocated to reduce the risk of T2DM^17, 18, 19^. Prediabetes is an intermediate state with plasma glucose levels ranging between normoglycemia and diabetes^20^. The traditional biomarkers for measuring the effect of diet in the context of prediabetes include Hemoglobin A1c (HbA1c), Fasting Plasma Glucose (FPG), Oral Glucose Tolerance Test (OGTT), lipid profile (Triglycerides, total cholesterol, high-density lipoprotein (HDL), low-density lipoprotein (LDL), fasting insulin, body mass index (BMI), waist circumference, and certain metabolites^21, 22^. However, responses to a given preventive intervention vary among individuals, thereby undermining the value of uniform recommendations. To test whether circulating miR-375 levels can serve as an effective biomarker to track diet-related effects in prediabetes, we conducted a pilot study examining classical biomarkers and circulating miR-375 levels in prediabetic individuals who practiced caloric restriction (CR) for 12 months **(Fig. 1m–q) (Table S1).** Caloric restriction is one form of DR in which individuals lower overall calorie intake^1^. Consistent with standard calorie restriction (CR) trial designs that evaluate conventional clinical endpoints after 12 months, anthropometric and biochemical parameters were assessed at baseline and 12 months post-intervention. Complete pre- and post-intervention measurements were available for all participants in the CR group (n = 10). Of the 18 measured clinical parameters, 17 showed no within-subject variation from baseline to post-intervention **(Table S1)**. Fasting glucose was the sole biochemical marker to demonstrate a statistically significant change after 12 months of CR, shifting from 107.4 ± 6.6 mg/dL at baseline to 93.32 ± 69.9 mg/dL post-CR (mean difference: -14.08 mg/dL, 95% CI {-21.63 to -6.534 }; raw p = 0.0022, FDR-adjusted q = 0.0484, clearing the Benjamini–Krieger–Yekutieli FDR discovery threshold (*p* < 0.0043 at *Q* = 5%)**(Fig. 1n)**. A nominal reduction/increase was also observed in BMR, LDL, fasting insulin, hip circumference and total bone weight, though these did not survive multiple-testing correction **(Fig. 1 n–p and Table S1)**. All remaining 12 anthropometric, body composition, insulin, and lipid parameters (including BMI, total cholesterol, triglycerides, HDL, 30-minute glucose, 2-h glucose, VLDL, weight, waist circumference, muscle mass and postprandial insulin) remained statistically unchanged even after 12 months of CR (all *q* > 0.05; **Table S1**).

We collected blood samples from prediabetic individuals at baseline, at 6 months of CR to assess miRNA levels, and at 12 months to assess biochemical parameters **(Fig. 1m)**. Total RNA was extracted from serum, and quantitative real-time RT-PCR was performed with U6 snRNA as a normalization control. In stark contrast to classical anthropometric and biochemical parameters—which require at least 12 months of sustained CR to manifest even limited clinical changes—TaqMan miRNA analysis revealed a marked 89 ± 12.3% reduction in circulating miR-375 levels in the CR group after just 6 months of intervention **(Fig. 1q)**. This pronounced early downregulation demonstrates that dietary restriction (DR/CR) rapidly modulates circulating miRNA expression well before conventional metabolic endpoints respond. Collectively, these data highlight circulating miR-375 as a promising, sensitive early biomarker for monitoring physiological responsiveness to dietary interventions such as caloric restriction.

### Competitive inhibition or complete loss of miR-375 increases lifespan under AL conditions

Since increasing miR-375 dosage decreased DR-dependent lifespan extension, we tested whether competitive inhibition or genetic loss of miR-375 recapitulated a DR-like state on the AL diet and resulted in a significant increase in lifespan **(Fig. 2a–h)**. MicroRNA sponges are transgenic lines that encode multiple miRNA target sites and function by sequestering miRNAs and blocking access to endogenous target mRNAs ^23^. MiRNA sponges knockdown miRNA activity in a tissue-specific manner and are used for functional depletion assessments in addition to complete knockout strains. To determine whether the DR effect of miR-375 was due to its role in the adult fat tissue, adult neurons, or adult gut, we utilized miR-375SP under the control of tissue-specific GeneSwitch GAL4 drivers. Interestingly, miR-375 inhibition in adult fat tissue increased median lifespan by 10.5% on the AL diet, with no significant change on the DR diet, indicating that miR-375 played a functional role in DR-dependent lifespan extension in fat tissue. Consistent with the decreased expression of miR-375 that we observed under DR conditions, no further increase in lifespan extension was observed upon inhibition of miR-375 in adult fat tissue in DR conditions **(Fig. 2a–b, S2a–b and Table S4)**. In contrast, miR-375SP overexpression in adult neurons did not alter lifespan on the AL diet but significantly increased lifespan under DR conditions (43 ± 2.89% increase in median lifespan), indicating that miR-375 extends lifespan in adult neurons by modulating DR-independent mechanisms **(Fig. 2c, d and Table S4)**. Lifespan was not altered upon overexpression of miR-375SP in the adult intestinal tissue under both AL and DR conditions **(Fig. 2e–f and Table S4)**.

**Fig. 2.**
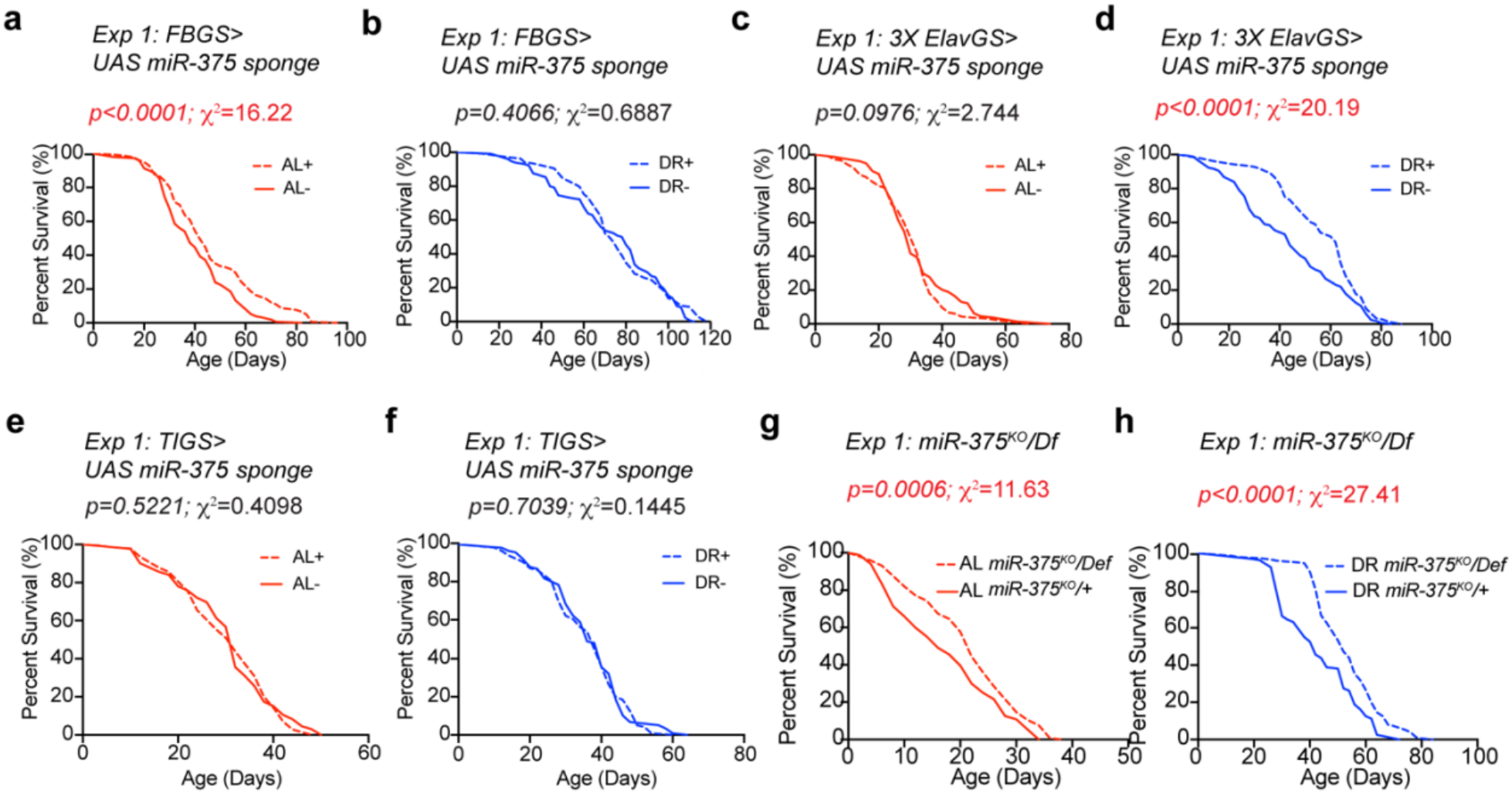
Competitive inhibition reveals a tissue-specific role of miR-375 in DR-dependent lifespan extension. **(a–f)** Survival analysis of flies that were exposed to *Ad libitum* (AL) or dietary restriction (DR) conditions in the presence (dotted red or blue lines) and absence of RU-486 (solid red or blue lines). (**a–b**) Adult fat-tissue-specific expression of miR-375SP (*FBGS > UAS miR-375SP*) leads to a statistically significant increase in lifespan under AL conditions (compare red solid and red dashed lines) and no change under DR conditions (compare blue solid and blue dashed lines) (see Table S4 for number of flies and median and maximum lifespan). (**c–d**) Inducible expression of miR-375SP in adult neurons (*3X ElavGS > UAS miR-375SP*) increased lifespan under DR conditions, and no effect was observed under AL conditions. (**e–f**) Inducible expression of miR-375SP in adult intestinal tissue (*TiGS > UAS miR-375SP*) did not alter lifespan under either AL or DR conditions. (**g–h**) miR-375 null mutants display a significant increase in lifespan upon exposure to both AL and DR diets. For statistical comparison of survival curves, p-values and ꭓ^2^ values were calculated with the log-rank test. Genotypes of strains used in this figure **(a–b)** FBGS> UAS miR-375SP: w^1118^; P {w [+mW.hs]=Switch1}106/ P{y[+t7.7] *w[+mC]=UAS-mCherry.mir-375.sponge.V2}attP40;P{y[+t7.7]w[+mC]=UAS-mCherry.mir-375.sponge.V2} attP2/+;* (**c–d**) *3X ElavGS >UAS miR-375SP: P{elav-Switch.O}GS-1A / P{y[+t7.7] w[+mC]=UAS-mCherry.mir-375.sponge.V2}attP40; P{elav-Switch.O}GS-3A, P{elav-Switch.O} GSG301/ P{y[+t7.7] w[+mC]=UAS-mCherry.mir-375.sponge.V2}attP2;* (**e–f**) *TiGS >UAS miR-375SP: w*; +/+; [P{Switch}TIGS-2] / P{y[+t7.7] w[+mC]=UAS-mCherry.mir-375.sponge.V2}attP40; P{y[+t7.7] w[+mC]=UAS-mCherry.mir-375.sponge.V2}attP2/+;* (**g–h**) *miR-375^KO^/Def: w[*]; TI{w[+mW.hs]= GAL4}mir-375[KO]/Df(2L)ED105, P{w[+mW.Scer\FRT.hs3]=3’.RS5+3.3’}ED105 and miR-375^KO^/+: w[*]; TI{w[+mW.hs]=GAL4}mir-375[KO]/+].*

Complete knockout of miR-375 resulted in a 37% increase in median lifespan in the AL diet and a 19 ± 6.78% increase in median lifespan in the DR diet **(Fig. 2g–h and Table S4)**.

Taken together, these data confirmed that miR-375 dosage in the adult fat tissue regulates DR-dependent lifespan extension. The increased lifespan in miR-375 null mutants in AL and DR diets is likely due to a combination of tissue-specific dosage effects involving both DR-dependent and DR-independent mechanisms.

### Timeless is a downstream effector of miR-375 in the DR pathway

MicroRNAs function by silencing their mRNA targets post-transcriptionally, and to identify functionally relevant downstream targets of miR-375, we examined mRNA targets with known roles in metabolism. One predicted miR-375 target with a conserved function is glycogen synthase (*GlyS*). To test whether altering miR-375 dosage changed glycogen levels, we quantified glycogen in flies with tissue-specific increases in miR-375 under AL and DR conditions **(Fig. S6a–d).** Overexpressing miR-375 in adult fat tissue and adult neurons significantly decreased glycogen levels under both AL and DR conditions, with a greater decrease under DR **(Fig. S6a–b)**. Consistent with the miR-375 overexpression data, glycogen levels were significantly increased in *mir-375^KO^* flies compared to the controls under AL or DR **(Fig. S6d).** To confirm whether *GlyS* was a bona fide target of miR-375, we performed luciferase reporter assays. The 3’UTR of *GlyS* contains two miR-375 binding sites, which we validated by luciferase reporter assays with the full UTR and each site individually **(Fig. S6e–g).** To test whether the DR phenotype observed with miR-375 was mediated by changes in *GlyS* mRNA levels, we tested whether *GlyS* overexpression in adult fat tissue or adult neurons mimicked miR-375 inhibition and increased lifespan under AL conditions **(Fig. S6i–n and Table S8).** However, increasing *GlyS* dosage did not increase lifespan under AL conditions (Median lifespan for *FBGS > UAS GlyS*, AL- = 34 d; AL+ = 33d; Median lifespan for 3X ElavGS> UAS GlyS, AL- = 28d; AL+ = 34d). These analyses confirmed that, despite being a miR-375 target, *GlyS* did not function as a downstream effector of miR-375 in the DR pathway.

A previously published study reported *Timeless* (*tim*) as a miR-375 target in the nervous system^24^. *Tim* mRNA harbors a miR-375 binding site in its coding region; therefore, we tested whether *Tim* functioned as a miR-375 effector in the DR pathway. Luciferase reporters with wild-type and mutant binding sites for miR-375 were co-transfected along with miR-375 or empty vector constructs into Kc167 cells, and fold repression in luciferase activity was measured. Overexpression of miR-375 led to a 1.95 ± 0.15-fold repression of luciferase activity in the wild-type construct and a 0.51 ± 0.15-fold repression in the mutant construct **(Fig. 3a–b).** To test whether the DR phenotype observed with miR-375 was mediated by changes in *Tim* mRNA levels, we tested whether *tim* overexpression in adult fat tissue or adult neurons mimicked miR-375 inhibition and increased lifespan under AL conditions **(Fig. 3e–f, S4 and Table S7).** Timeless overexpression in adult fat tissue increased median lifespan by 30% on the AL diet, indicating that miR-375 played a functional role in DR-dependent lifespan extension by modulating the level of *tim* in fat tissue **(Fig. 3e and S4) (Table S7)**. In contrast, miR-375SP overexpression in adult neurons did not alter lifespan on the AL diet **(Fig. 3f)**. To examine whether the DR phenotype associated with overexpression of miR-375 in the adult fat tissue is due to repression of *tim*, we tested survivability of flies upon knockdown of *tim (tim^RNAi^)* in the adult fat tissue. Consistent with knockdown of miR-375 (7.2% ± 3.2% reduction in median lifespan), a statistically significant decrease in lifespan was observed in *FBGS > UAS tim^RNAi^* flies (9% ± 5.4% reduction in median lifespan) **(Fig. 3g–i, S4 and Table S7)**. Next, we tested whether fat tissue-specific overexpression of timeless could rescue the decrease in lifespan observed with miR-375 overexpression under DR conditions **(Fig 3j)**. Overexpression of *tim* in adult fat tissue (*FB GS >UAS tim*) did not alter lifespan significantly; however, overexpression of *tim* together with *UAS mir-375* was able to reverse the decrease in lifespan observed upon overexpression of miR-375 **(Fig 3h, k–l and S4 and Table S7)**. Given that the overexpression was performed with *tim* cDNA that harbors the miR-375 binding site, we also tested whether the increase in lifespan observed with functional inhibition of miR-375 (*FBGS > UAS miR-375SP*) under AL conditions was reversed by knocking down endogenous *tim* in cells that express the miR-375 sponge (*FBGS > UAS tim^RNAi^; UAS miR-375SP*) **(Fig. 3m–p and Table S7)**. Overexpression of miR-375SP in the adult fat tissue results in a ∼10.7% increase in lifespan under AL conditions that is reversed upon knockdown of *tim* in the same cells **(Fig. 3n, p)**. Together these data indicate that tim is the downstream effector of miR-375 in the DR pathway.

**Fig. 3.**
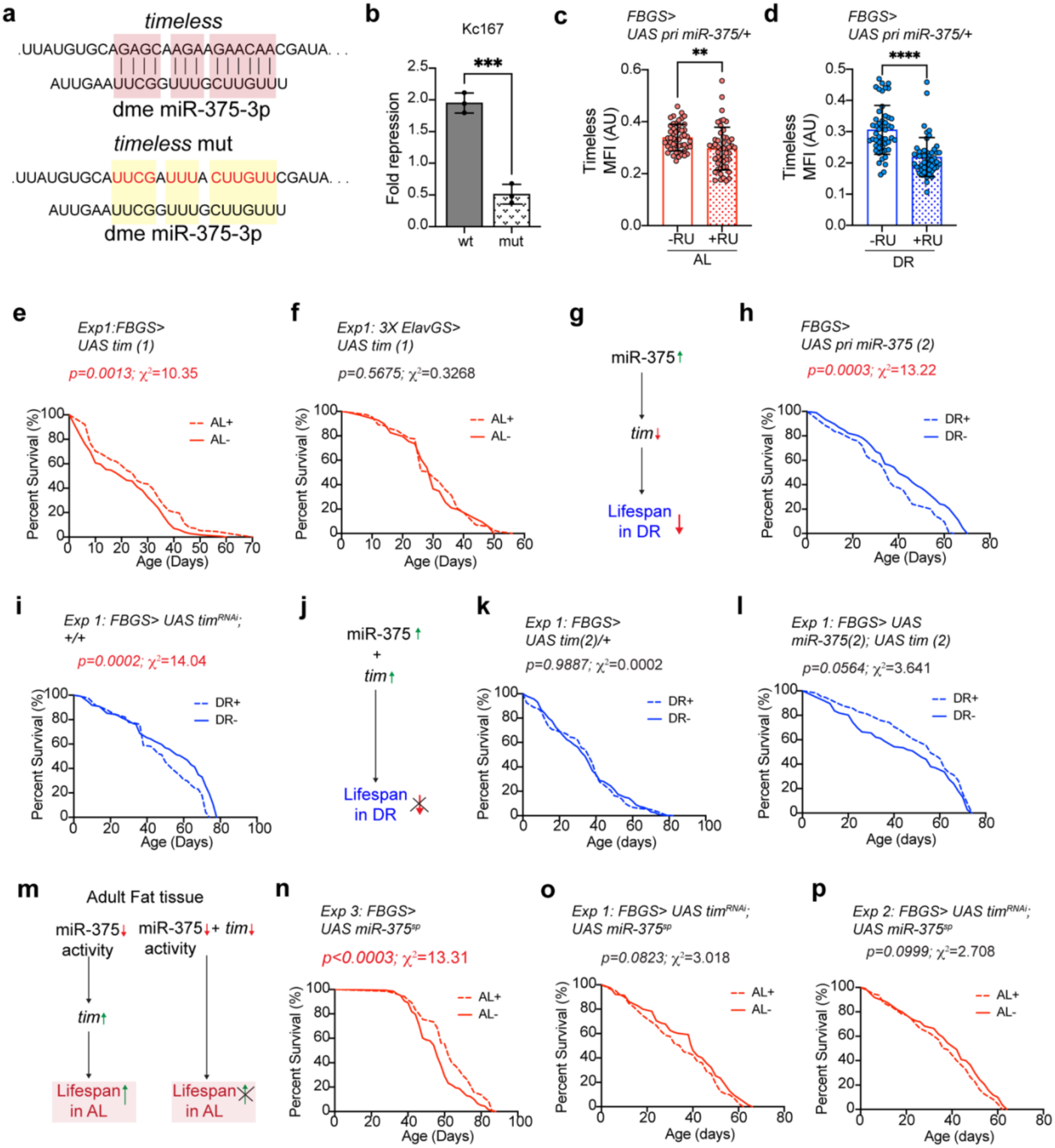
miR-375 regulates DR-dependent lifespan extension by posttranscriptional silencing of *timeless (tim).* (**a**) Luciferase reporter constructs carrying the timeless ORF with either a wild-type or mutant miR-375 binding site were generated. The seed region and other base-pairing regions of the miR-375-*timeless* interaction are highlighted in pink (wild-type) and yellow (mut). The mutated bases are highlighted in red font. (**b**) The luciferase reporter constructs were transfected into Kc167 cells with or without a miR-375 expression vector. We measured fold repression of Luciferase activity, and the bar data are shown as mean ± SD with individual values. \*\**p* < 0.01, \*\*\**p* < 0.001, ****p< 0.0001, *n* = 3 replicates. The data * statistically analyzed using a t-test with Welch’s correction. (**c–d**) Timeless expression in the fat tissue of *FB GS> UAS pri-miR-375* flies that were fed an AL diet (c) or DR diet for 10 days. Overexpressing miR-375 led to a greater drop in timeless protein in the fat tissue of flies fed a DR diet. (**e**) Overexpression of timeless in the adult fat tissue led to a significant increase in lifespan of flies that were fed an AL diet (Median lifespan: AL- is 20 days; AL + is 26 days). (**f**) Overexpression of timeless in adult neurons did not alter the lifespan of flies that were fed an AL diet. (**g**) We hypothesize that increased miR-375 dosage in adult fat tissue decreases DR-dependent lifespan extension by downregulating *timeless*. (**h**) To test this hypothesis, we confirmed that miR-375 overexpression significantly decreased DR-dependent lifespan extension. (**i**) Knockdown of timeless in adult fat tissue leads to a significant decrease in DR-dependent lifespan extension that is consistent with increased dosage of miR-375. (**j–l**) We next examined whether increasing timeless levels in adult fat tissue can rescue the DR-phenotype of flies that overexpress miR-375. (**k**) Overexpression of *timeless* in adult fat tissue does not alter the lifespan of flies that are fed a DR diet. (**l**) Overexpression of timeless rescues the miR-375 overexpression phenotype (compare h with l). (**m–n**) We tested whether the increase in lifespan of flies that overexpress miR-375 sponge (n) in adult fat tissue is suppressed by knockdown of timeless. (**n**) Overexpression of miR-375 sponge in adult fat tissue leads to an increase in lifespan on an AL diet (compare red solid and red dashed lines). (**o–p**) The increased lifespan of flies that overexpress miR-375 sponge is suppressed upon knockdown of timeless in adult fat tissue. For statistical comparison of survival curves, p-values and ꭓ^2^ values were calculated with the log-rank test. Genotypes of strains used in this figure: (**c–d**) *FBGS >UAS pri-miR-375: w^1118^; P {w [+mW.hs]=Switch1}106/+; P{y[+t7.7] w[+mC]=UAS-mir-375.S}attP2}/+;* (**e**) *FBGS>UAS tim (1): w^1118^; P {w [+mW.hs] =Switch1}106/ P{w[+mC]=UAS-tim.Y}2-1;* (**f**) *3X ElavGS >UAS tim: P{elav-Switch.O} GS-1A / P{w[+mC]=UAS-tim.Y}2-1; P{elav-Switch.O}GS-3A, P{elav-Switch.O} GSG301/ +;* (**h**) *FBGS>UAS pri miR-375 (2): w^1118^; P {w [+mW.hs] =Switch1}106/ P{y[+t7.7] w[+mC]=UAS-mir-375.S}attP16;* (**i**) *FBGS> UAS tim^RNAi^: w^1118^; P {w [+mW.hs] =Switch1}106/ P{y[+t7.7] v[+t1.8]= TRiP.HMS02031}attP40;* (**k**) *FBGS>UAS tim (2): w^1118^; P {w [+mW.hs] =Switch1}106/ +; M{w[+mC]=UAS-tim.s}ZH-86Fb/+*; (**l**) *FBGS> UAS miR-375(2)/+; UAS tim(2): w^1118^; P {w [+mW.hs] =Switch1}106/ P{y[+t7.7] w[+mC]=UAS-mir-375.S}attP16; M{w[+mC]=UAS-tim.s}ZH-86Fb/+;* (**n**) *FBGS>UAS miR-375^sp^: w^1118^; P {w [+mW.hs] =Switch1}106/ P{y[+t7.7] w[+mC]=UAS-mCherry.mir-375.sponge.V2}attP40; P{y[+t7.7] w[+mC]=UAS-mCherry.mir-375.sponge.V2}attP2/+;* (**o, p**) *FBGS>UAS tim^RNAi^; UAS miR-375^sp^: w^1118^; P {w [+mW.hs] =Switch1}106/ P{y[+t7.7] v[+t1.8]= TRiP.HMS02031}; P{y[+t7.7] w[+mC]=UAS-mCherry.mir-375.sponge.V2}attP2/+*.

### miR-375 dosage increases resistance to starvation and behavioral resilience to unpredictable stressors in a DR-dependent manner

Dietary restriction, imposed by reducing the protein content in the diet, has been shown to increase resistance to starvation in *Drosophila melanogaster* by increasing lipid turnover ^5^. Our lifespan analysis indicated that miR-375 dosage in adult fat tissue altered lifespan in a DR-dependent manner. To test whether altered miR-375 levels affect survivability under starvation stress, we overexpressed miR-375 in adult fat tissue, adult neurons, or adult gut for 20 days under AL and DR conditions, followed by starvation, and quantified survivability. Exposing flies to DR resulted in a significant increase in the survivability of control flies (-RU486) under starvation **(Fig. 4 a–d)**. Fat-specific and neuron-specific overexpression of miR-375 resulted in an 11. 1% and 5.5% decreases in median lifespan on the AL diet, respectively, and 22.0 ± 0.84% and 11.8 ± 3.1% decreases in median lifespan on the DR diet, respectively **(Fig. 4 a–b)**. The fat tissue in flies is equivalent to the mammalian adipose tissue and acts as a metabolic sensor, and increased turnover of fat is implicated in the increased resistance to starvation upon DR. Overexpression of miR-375 in the adult gut led to a greater decrease in AL-fed flies (35 ± 10%) than in flies that were fed a DR diet (25 ± 3%) **(Fig. 4c)**. To test whether decreasing miR-375 dosage increased resistance to starvation after exposure to AL conditions, we used the *Actin GS* driver to ubiquitously overexpress miR-375. *Actin GS>UAS miR-375* flies fed an AL diet before starvation showed a significant increase in survivability (10.5% increase in median lifespan), with no significant effect after exposure to the DR diet **(Fig. 4d)**. These findings identify miR-375 as a modulator of starvation resistance upon DR primarily in fat tissue.

**Fig. 4.**
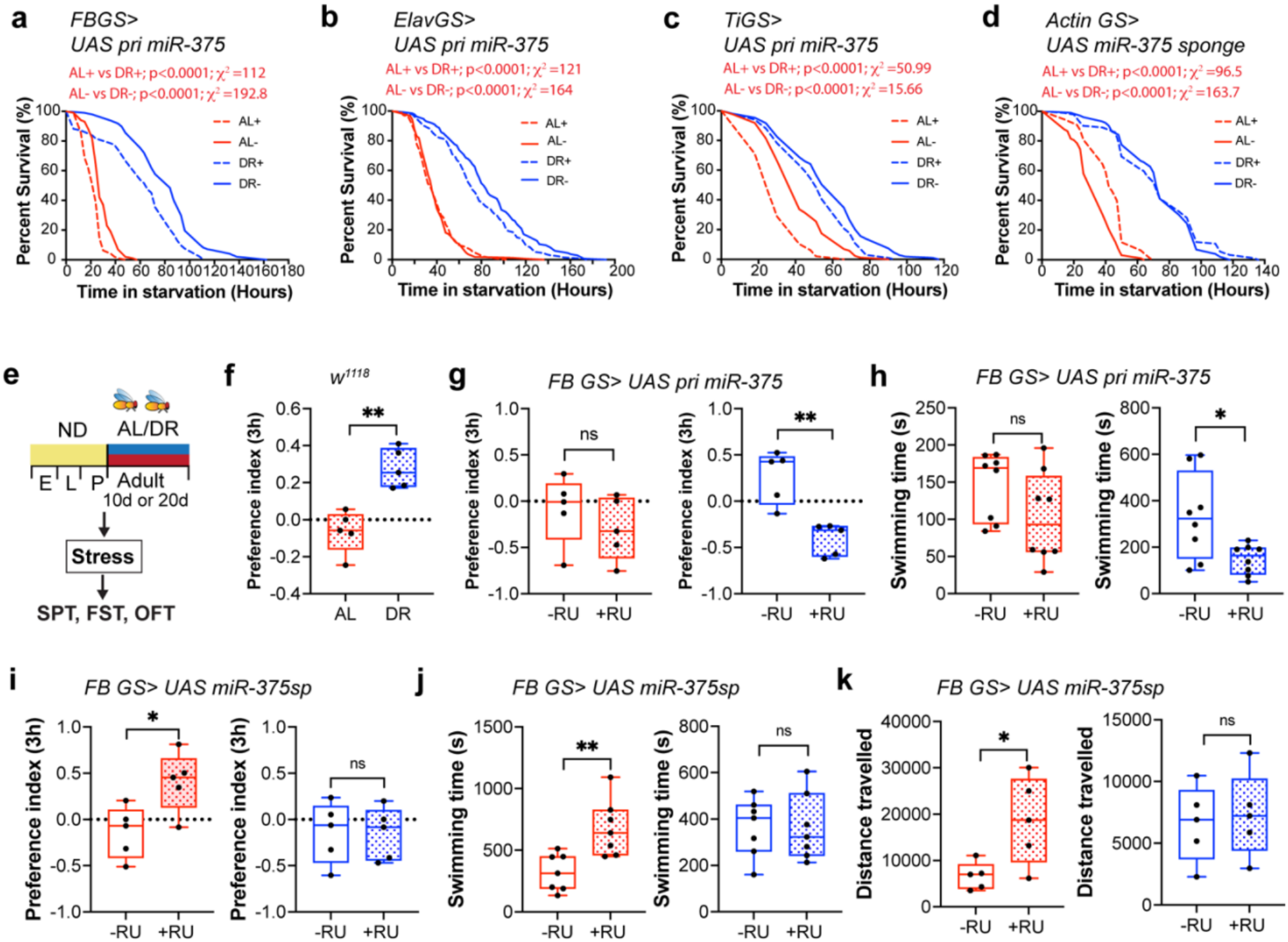
miR-375 regulates DR-dependent healthspan enhancement and alters aging-associated metabolomic signatures. (**a-c**) Survivability of *FB GS>UAS pri-miR-375* (**a**)*, 3XElavGS>UAS pri-miR-375* (**b**) and *TiGS>UAS pri-miR-375* (**c**) flies upon starvation. Flies were fed an AL or DR diet for 20 days, then transferred to starvation medium, and survivability was measured. (**a, b**) Overexpression of miR-375 in adult fat tissue and adult neurons resulted in a greater decrease in lifespan of flies that were fed a DR diet as compared to the AL diet (Median lifespan of *FBGS > UAS pri-miR-375* in: AL- is 27 days; AL + is 24 days: DR- is 84 days and DR + is 66 days; Median lifespan of *3X ElavGS > UAS pri-miR-375* in: AL- is 36 days; AL + is 34 days: DR- is 83 days and DR + is 71 days). (**c**) Overexpression of miR-375 in the adult gut led to a greater decrease in lifespan of flies that were fed an AL diet compared to flies that were fed a DR diet (Median lifespan of *TiGS > UAS pri-miR-375* in: AL- is 42 days; AL + is 24 days; DR- is 66 days and DR + is 51 days). For the second replicates of these experiments, refer to Fig. S4 and Table S6. (**d)** Functional depletion of miR-375 ubiquitously increased resistance to starvation under AL conditions and had no effect under DR (*ActinGS> UAS miR-375_sp_* in: AL- is 38 days; AL + is 42 days; DR- is 72 days; DR + is 72 days). (**e**) Schematic representing the dietary scheme and stress regime prior to behavioral assessment. Flies were developed on a regular diet, and 2 - 3-day-old flies were transferred to an AL or DR diet for 10 or 20 days, following which they were exposed to a short, variable stress regime comprising heat shock at 37°C (30 min), fasting (8 h), social isolation (18 h), and cold shock at −5°C (20 min). Three behavioral tests were performed after exposure to the stress regimen: the sucrose preference test (SPT), forced swimming test (FST), and Open field test (OFT). (**f**) The sucrose preference of stressed wild-type flies that were fed a DR diet was significantly higher than that of stressed flies that were fed an AL diet for 10 days. Each circle represents the preference index using 10 flies. The boxplots show the mean, and the box spans from the first quartile to the third quartile. The whiskers extend from the box to the minimum and maximum data points. (**g**) *FBGS> UAS pri-miR-375* stressed flies pre-fed a DR+ RU-486 diet for 20 days showed a significant decrease in preference index compared with flies fed a DR- RU-486 diet. However, the preference index of stressed flies that were pre-fed an AL+ RU-486 diet was not significantly different from flies that were pre-fed an AL- RU-486 diet. Each data point represents a group of 10 flies. The p-value was calculated using the unpaired *t*-test with Welch’s correction. (**h**) The latency to first immobility/swimming time (seconds) of *FBGS> UAS pri-miR-375* stressed flies that were fed an AL or DR diet. Each circle represents the latency to first immobility using a single fly. Overexpression of miR-375 significantly reduced immobility in stressed flies on the DR diet, and no significant difference was observed between controls and miR-375 overexpressers on the AL diet. (**i-k**) Functional inhibition of miR-375 in *FBGS> UAS miR-375* sponge-expressing stressed flies led to a significant increase in preference index, indicating decreased anhedonia (**i**), increased latency time to immobility bout, indicating decreased despair-like behavior (**j**), and significantly increased distance traveled, indicating increased exploratory or decreased depression-like behavior (**k**) under AL conditions. No significant difference was observed when control and miR-375 flies were pre-fed a DR diet prior to exposure to stress. For FST and OFT, data are represented as the mean ± SD, *n* = 5. \**p* < 0.05 by Student’s *t* test. Genotypes of strains used in this figure (**a, g, h**) *FBGS >UAS pri-miR-375: w^1118^; P {w [+mW.hs]=Switch1}106/+; P{y[+t7.7] w[+mC]=UAS-mir-375.S}attP2}/+;* (**b**) *3X ElavGS >UAS Pri-miR-375: P{elav-Switch.O}GS-1A / +; P{elav-Switch.O}GS-3A, P{elav-Switch. O} GSG301/ P{y[+t7.7] w[+mC]=UAS-mir-375.S}attP2;* (**c**) *TiGS >UAS miR-pri-miR-375: w*; +/+; [P{Switch}TIGS-2] / P{y[+t7.7] w[+mC]=UAS-mir-375.S}attP2};* (**d**) *ActinGS> UAS miR-375^sp^: w[*]; P{Act5C(-FRT) GAL4.Switch.PR} 255B/P{y[+t7.7] w [+mC]=UAS-mCherry.miR-375.sponge.V2} attP40; P{y[+t7.7] w[+mC]=UAS-mCherry. mir-375.sponge.V2} attP2/+;* (**f**) *w^1118^;* (**i-k**) *FBGS> UAS miR-375SP: w^1118^; P {w [+mW.hs]=Switch1}106/ P{y[+t7.7] w[+mC]=UAS-mCherry. mir-375. sponge. V2} attP40; P{y[+t7.7]w[+mC]=UAS-mCherry.mir-375sponge V2} attP2/+*.

Energy restriction has been shown to affect mood and psychological well-being; hence, we tested whether implementing dietary restriction enhanced resilience to a short-variable stress regime that we had shown previously to induce depression-like behavior in flies^25,26^. To examine the effect of dietary restriction on stress-induced behavior, flies were administered an AL or DR diet for 10 or 20 days, followed by exposure to a short variable stress regime comprising heat shock at 37°C, fasting, social isolation and cold shock at - 5°C and then assessed using the sucrose preference test (SPT) to quantify anhedonia, forced swimming test (FST) to quantify despair-like behavior and/or open field test (OFT) to assess exploratory behavior **(Fig. 4e)**. Anhedonia, a well-known symptom of depression, is the lack of interest in pleasurable activities and is measured by a sucrose preference test (SPT). 2-3-day-old wild-type flies (*w^1118^*) that were pre-fed an AL or DR diet for 10 days were offered a choice between 5% sucrose and water, and their anhedonia was tested by measuring the sucrose preference Index. Stressed flies that were pre-administered a DR diet displayed a significantly higher preference index compared to flies that were pre-fed an AL diet (Sucrose preference index (PI): AL= -0.0642 ± 0.1; DR= 0.276 ± 0.09) **(Fig. 4f)**. To examine whether miR-375 dosage alters stress-induced behavior in a DR-dependent manner, we overexpressed miR-375 in adult fat tissue for 20 days under AL and DR conditions, followed by exposure to the stress regime, and performed SPT and FST. Administering a DR-RU-486 diet (blue bar graphs without pattern) to *FBGS > UAS pri-mir-375* resulted in a significant increase in the PI compared with flies administered an AL-RU-486 diet (Red bar graphs without pattern) prior to exposure to the stress regime **(Fig. 4g)**. Overexpression of miR-375 (+RU-486 panels) resulted in a statistically significant drop in PI under DR (PI: DR-RU-486 = 0.26 ± 0.253; DR + RU-486 = -0.4094 ± 0.154), with no significant difference under AL (PI: AL-RU-486 = 0.26 ± 0.253; AL + RU-486 = -0.4094 ± 0.154), indicating the overexpression of miR-375 under DR led to a stronger disinterest in reward seeking behavior as compared to AL-fed flies **(Fig. 4g)**. We further used FST to quantify behavioral despair by measuring the time to latency/immobility in an aqueous column, providing an independent index of motivational state and stress-coping behavior under AL and DR conditions. Overexpression of miR-375 in the adult fat body resulted in a statistically significant reduction in the immobility time under DR conditions (Immobility time: DR-RU-486 = 332 ± 173; DR + RU-486 = 147 ± 61), as compared to AL conditions (Immobility time: AL-RU-486 = 146 ± 42; AL + RU-486 = 103 ± 57) **(Fig. 4h).** To examine the impact of miR-375 overexpression on exploratory behavior, we performed an OFT adapted for flies. *FB GS> UAS pri miR-375* flies were administered an AL or DR diet for 20 days, followed by exposure to the previously described stress regimen, then individually transferred to a novel arena; their movement was recorded for 5 minutes after a 2-minute acclimatization period. In this assay, we did not observe any significant difference in distance traveled by flies that overexpress miR-375 under both AL and DR conditions (data not shown). These behavioral data were consistent with the lifespan analysis, which indicated a DR-dependent reduction in lifespan in flies that ectopically express miR-375 in adult fat tissue.

We then examined whether competitively inhibiting miR-375 activity by overexpressing the miR-375 sponge provided behavioral resilience under AL conditions. The *FBGS> UAS miR-375SP* flies were administered an AL or DR diet for 20 days, followed by exposure to the stress regimen, and SPT, FST and OFT were performed **(Fig. 4i–k)**. Consistent with the lifespan data, overexpression of the miR-375 sponge resulted in a statistically significant increase in PI in SPT (PI: AL-RU-486 = -0.14 ± 0.25; AL + RU-486 = 0.41 ± 0.298) **(Fig. 4i)**, an increase in time to immobility in FST (Immobility time (s): AL-RU-486 = 320 ± 139; AL + RU-486 = 679 ± 213) **(Fig. 4j)**, and an increase in distance traveled in OFT(Distance traveled (a.u.): AL-RU-486 = 6626 ± 2660; AL + RU-486 = 18633 ± 8440) **(Fig. 4k)**, while no significant difference was observed upon overexpression of the miRNA sponge under DR conditions, presumably because the level of miR-375 are already low in DR. Taken together, these data indicate that modifying miR-375 dosage can promote healthspan by enhance resistance to starvation and stress-induced behavioral resilience in a DR-specific manner.

### Increased miR-375 expression in the adult fat tissue alters metabolic homeostasis

Metabolite profiling has been utilized to identify biomarkers of aging in *Drosophila*^27, 28^. To examine how miR-375 influences metabolic pathways under DR conditions, we performed metabolomics on adult fat tissue from 20-day-old flies overexpressing miR-375 under DR. *FB-GS>UAS pri-miR-375* flies were fed a DR diet for 20 days in the presence or absence of RU-486 and processed for metabolomic analysis. This analysis revealed extensive alterations in amino acid, carbohydrate, lipid, nucleotide, and redox-associated metabolism **(Fig. 5a–g)(Extended Data Table S2)**.

**Fig. 5.**
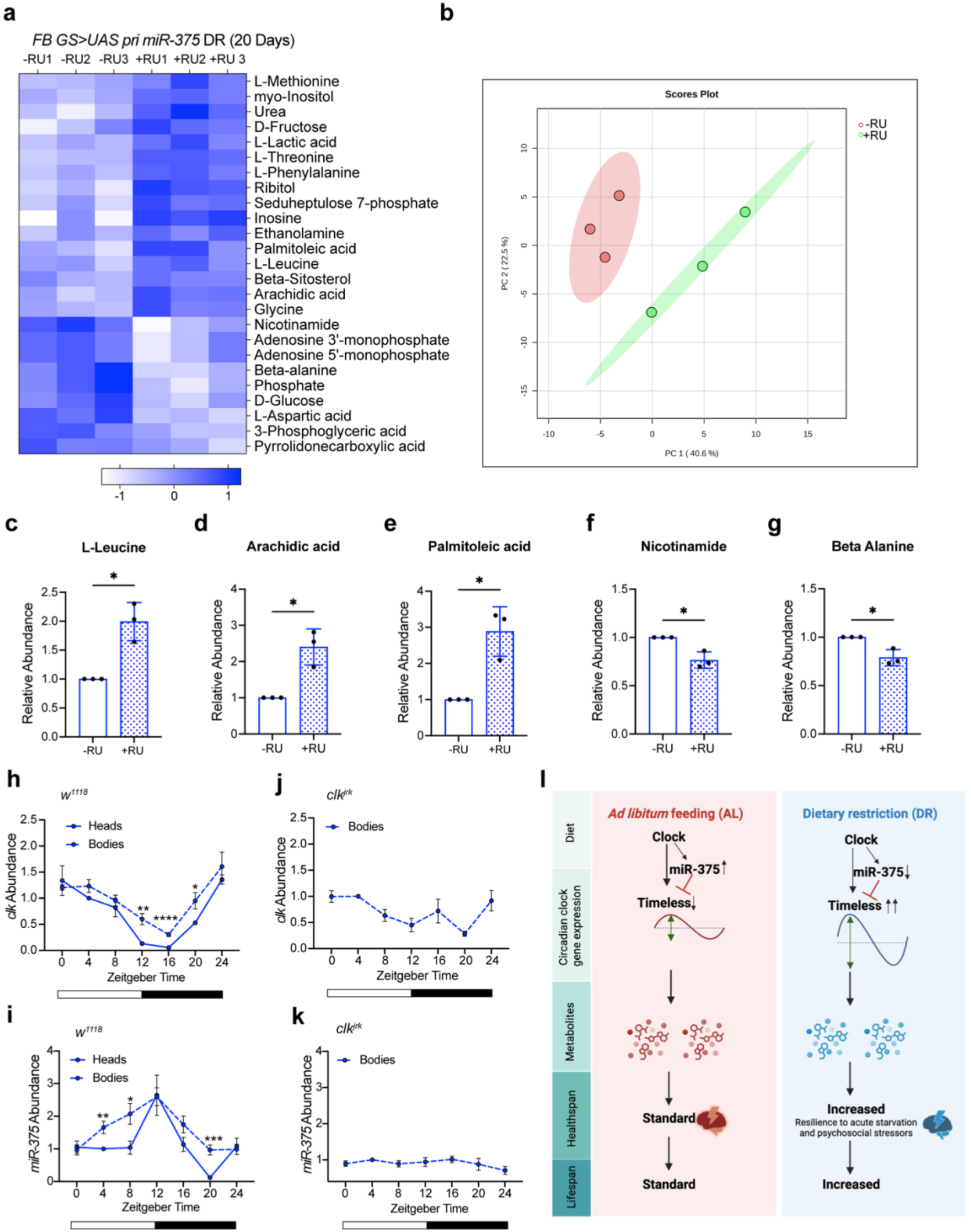
Clock regulates miR-375 in both head and peripheral tissues. **(a–g)** *FB-GS>UAS pri-miR-375* flies were fed a DR diet for 20 days and whole lysates were analyzed using GC-MS. **(a)** Heatmap showing the top 25 significantly altered metabolites in the whole body of DR-fed (+RU) *FBGS>UAS pri-miR-375* flies in comparison to flies raised on DR diet in the absence of RU-486(-RU). Metabolomics analysis was performed using three biological replicates for both the control and miR-375-overexpressing (OE) groups. (**b)** Projection of miR-375OE and control metabolite samples onto principal components 1 and 2 (PC1 vs. PC2), explaining 40.6% and 22.5% of variance, respectively. Red points indicate solvent (Ethanol) fly food-fed controls, and green points indicate metabolites in RU-486-fed flies. **(c–f)** L-Leucine, Arachidic acid, myristic acid, and Palmitoleic acid levels are significantly increased systemically of DR-fed flies that overexpress miR-375 in comparison to controls. (**g)** Beta-alanine levels were reduced in miR-375OE flies compared to control flies. Error bars indicate the mean ± S.D. (**h, j)** Clock and miR-375expression in head (blue solid line) and body (blue dashed line) tissues of w*^1118^* flies that were fed a DR diet for 10 days. (**h)** Daily relative mRNA levels of the *Clk* mRNA normalized to ZT4 values of the head tissue sample (set to 1). (**i)** The levels of miR-375 in head and body tissue of flies that were fed a DR diet for 10 days normalized to ZT4 values of the head tissue sample. (**j–k)** The circadian expression of *Clk* and miR-375 is lost in *Clk^jrk^* mutant body tissue samples. The white and black horizontal lines mark the 12 h light and dark periods. Each data point represents mean ± SEM (error bars) of three biological replicates. *P < .05 (two-tailed t-test). (**l)** Schematic of the proposed role of miR-375 in the DR pathway. Under AL conditions, miR-375 levels are high and timeless amplitude is suppressed, leading to standard lifespan. Under dietary restriction (DR), miR-375 levels are reduced, leading to increased timeless amplitude and metabolomic reprogramming that increases healthspan (resilience to stress) and lifespan. Genotypes of strains used in this figure**: (a–g)** *FBGS >UAS pri-miR-375: w^1118^; P {w [+mW.hs]=Switch1}106/+; P{y[+t7.7] w[+mC]=UAS-mir-375.S}attP2}/+;***(h–i)** *w^1118^*; **(j–k)** *clk^jrk^*.

The levels of L-methionine, L-leucine, and L-phenylalanine were elevated, whereas β-alanine levels were reduced **(Fig. 5c–g)**. Methionine and leucine metabolism is linked to nutrient-sensing pathways, including TOR signaling, which regulates growth, autophagy, and lifespan. The accumulation of these amino acids despite reduced dietary protein may reflect altered amino acid utilization, protein turnover, or metabolic adaptation to nutrient limitation.

Carbohydrate-associated metabolites were also affected, with increased D-fructose and L-lactic acid and decreased 3-phosphoglyceric acid, suggesting changes in carbohydrate metabolism and glycolytic intermediate availability. These changes in carbohydrate metabolism may reflect alterations in the balance between energy production and consumption. Lipid-associated alterations included increased arachidic acid and palmitoleic acid, together with elevated ethanolamine, indicating remodeling of fatty acid and phospholipid-associated metabolism. In addition, inosine was increased, suggesting altered purine metabolism or nucleotide turnover. Decreased nicotinamide and pyroglutamic acid further indicated changes in metabolites associated with NAD metabolism and glutathione-related pathways, respectively.

Principal component analysis (PCA) revealed distinct clustering of miR-375 overexpression flies (+RU-486) and controls (-RU-486) maintained on DR diet, indicating global divergence in their metabolic profiles **(Fig. 5b)**. Collectively, these data demonstrate that miR-375 overexpression substantially alters the metabolomic profile of flies under conditions that normally promote longevity. Given the shortened lifespan of *FBGS> UAS pri-miR-375* flies, these metabolic differences suggest early metabolic dysregulation involving pathways associated with aging.

### Clock modulates miR-375 and *timeless* in the DR pathway

Timeless (*tim*) is a core, conserved component of the circadian clock and is transcriptionally regulated by the Clock (Clk)-Cycle (Cyc) complex, which drives rhythmic expression of core clock genes. Given our findings that miR-375 regulates *tim*, we tested whether miR-375 expression in adult fat tissue was transcriptionally regulated by Clk under DR conditions, thereby establishing an additional layer of regulation within the circadian clock machinery. The daily expression profiles of *Clk* and miR-375 were analyzed in the head and body tissue of wild-type female flies that were fed a DR diet for 10 days by qRT-PCR at ZT0, 4, 8, 12, 16, 20 under Light-Dark (LD) conditions **(Fig. 5h– k).** *Clk* mRNA levels oscillate, peaking at ZT0 and troughing at ZT16. The levels of *Clk* are significantly higher in the body tissue compared to the head tissue at time points ZT 12, 16, and 20 **(Fig. 5h).** The expression levels of miR-375 also oscillate with a peak observed at ZT12 **(Fig. 5i)**. To examine whether Clk is involved in the circadian expression of miR-375, we examined expression of both *Clk* and miR-375 in *clk^jrk^* mutants that harbor a mutation that disrupts circadian rhythms^29^. The rhythmic expression of both *clk* and miR-375 was abolished in *clk^jrk^* mutants **(Fig. 5j–k).** This indicates that Clk functions as an upstream regulator of miR-375, likely in a cell-type-specific manner under DR conditions.

Together these data reveal a transcriptional–post-transcriptional regulatory circuit linking circadian clock function, miRNA-mediated regulation of *timeless*, and dietary restriction-dependent metabolic homeostasis and longevity.

## Discussion

Reducing dietary protein has been shown to increase lifespan and healthspan across diverse species, including *Drosophila*. MicroRNAs are a class of noncoding RNAs that have been shown to be modulated by dietary restriction (DR)^3^. Here, we characterized the role of the conserved miRNA miR-375 in DR-mediated lifespan extension and improved healthspan in *Drosophila melanogaster*. We find that miR-375 levels are reduced upon dietary restriction in flies and in humans practicing a form of dietary restriction i.e., caloric restriction. Reducing miR-375 in adult fat tissue of flies extends lifespan, improves resistance to starvation, and enhances resilience to psychosocial stressors. Given the increase in the number of individuals with prediabetes worldwide, there is a need to identify biomarkers that can track the effect of dietary/non-genetic interventions in the context of prediabetes. This study has identified circulating miR-375 as one such potential biomarker.

Our analysis reveals that miR-375 mediates its effects by regulating *timeless* mRNA. *Timeless (tim)* has been previously shown to be involved in lipid turnover and energy homeostasis ^5^. Unlike most genes, this binding site for miR-375 is present in the coding region of *tim* and not its 3’UTR. MicroRNA binding sites located within the coding regions (CDS) of target mRNAs are generally less effective than those in the 3′ untranslated regions (3′ UTRs), partly because they are traversed by translating ribosomes. Ribosome movement can displace or destabilize Argonaute-containing RNA-induced silencing complexes (RISCs), limiting the duration of miRNA–target interactions and reducing the opportunity for efficient repression. Consequently, CDS-associated miRNA binding is often more transient and may predominantly influence translation rather than promote extensive mRNA degradation, although this distinction is likely not absolute. Dietary protein restriction, which can reduce global protein synthesis by modulating TOR signaling and translational activity, may alter the dynamics of miRNA-mediated repression at such sites. Reduced ribosome occupancy or slower ribosome elongation could increase RISC accessibility or residence time at coding-region binding sites, thereby enhancing translational repression of target mRNAs in tissues like the adult fat body, which plays an important role in nutrient sensing and metabolic regulation. Conversely, under AL conditions, more active translation and frequent ribosome transit could limit sustained RISC occupancy and attenuate repression. This is also reflected in our analysis of Tim protein expression by immunostaining in the adult fat tissue of flies that overexpress miR-375 in AL and DR, where we observed stronger repression in DR than in AL **(Fig. 3c, d)**. In a previous study, dietary restriction was shown to enhance the amplitude of *tim* in peripheral tissues, which leads to increased lifespan by enhancing lipid turnover^5^. We propose that miR-375-mediated regulation of timeless under dietary restriction adds another regulatory layer within the circadian clock.

In *Drosophila*, the Clk-Cyc complex activates transcription of *Per* and *Tim*. Per and Tim proteins accumulate, form complexes and enter the nucleus, where they inhibit Clk-Cyc transcriptional activity. This negative feedback is essential for generating circadian oscillations^30^. Reduced miR-375 expression under DR could relieve posttranscriptional repression of *timeless*, allowing increased Tim protein synthesis in peripheral tissues. Given Tim’s role in Per stabilization and the formation of the Per-Tim negative feedback complex, increased Tim availability could alter the timing and strength of Clk-Cyc-mediated transcriptional repression, affecting the amplitude and temporal organization of circadian oscillations and their downstream metabolic outputs. We also observed that rhythmic miR-375 expression in body tissue is abolished in the *clk^jrk^* mutant, indicating that its temporal expression depends on an intact CLK-associated clock mechanism. Consistent with this observation, in silico analysis of the genomic region surrounding the pri-miR-375 locus identified a canonical E-box (CACGTG) 9 nucleotides downstream of the pri-miR-375 sequence and additional non-canonical E-box-like sequences upstream. These observations raise the possibility that miR-375 may be transcriptionally regulated by circadian clock components, potentially through Clk/Cyc-mediated regulation. Notably, our finding that miR-375 targets timeless suggests a possible reciprocal regulatory relationship between miR-375 and circadian clock machinery under conditions of reduced protein availability.

Dietary restriction (DR) extends lifespan in *Drosophila melanogaster*, in part through changes in nutrient sensing and metabolic regulation. Our findings indicate that adult fat-specific miR-375 overexpression modifies this response, shortening lifespan under DR conditions despite no detectable lifespan effect under AL conditions. Metabolomic profiling of flies overexpressing miR-375 under DR revealed extensive alterations in amino acid homeostasis, carbohydrate utilization, lipid metabolism, nucleotide turnover, and redox-associated pathways. The increases in methionine and leucine are particularly noteworthy, given the involvement of amino acid sensing and TOR signaling in regulating DR-mediated longevity. Concurrent changes in glycolytic intermediates, fatty acid-associated metabolites, nicotinamide, and pyroglutamic acid suggest additional alterations in energy and redox homeostasis. These findings suggest that miR-375 overexpression interferes with metabolic adaptations that contribute to DR-mediated lifespan extension. Many of these changes reverse specific DR-associated metabolic signatures, and others represent a distinct metabolic response to gene overexpression. Collectively, our results support a role for miR-375 in modulating the relationship between nutritional status, metabolic homeostasis, and longevity.

In summary, our analyses have identified miR-375 as a modulator of the DR pathway. miR-375 is regulated by Clock and dietary restriction, represses *timeless,* and alters metabolism in peripheral tissues, extending lifespan. This dietary-restriction-mediated modulation of miR-375 is conserved in humans, and this study shows that changes in miR-375 can track diet-related reversal of prediabetes to normoglycemia. Thus, it opens the avenue for miRNA-based biomarker panels to track the effect of diet in preventing age-related diseases.

## Methods

### *Drosophila* lines and husbandry

Flies were reared on a standard yeast-based diet at 25°C and 50% humidity, in a 12 h light/12 h dark (LD) cycle. *Drosophila melanogaster w^1118^* was utilized as a control strain and has been in the laboratory since 2017. The UAS-pri miR-375 (59917, 59916), UAS miR-375 sponge line (61436), UAS timeless (80686, 80690), UAS timeless RNAi (40864), *Clk^Jrk^*(80927), Muscle GS (59937), were obtained from Bloomington *Drosophila* Stock Centre. 3X Elav GS line was a gift from Scott Pletcher’s lab; TiGS line was a gift from David Walker’s laboratory. The strains used in the study are listed in Table S2. All the lines used for lifespan experiments were backcrossed three times into a homogeneous control background (*w^1118^*) as described in our previous study^26^. Unless otherwise noted, all lifespan assays utilized adult mated (48h after eclosion) female flies of the indicated ages. All the experiments were performed under controlled conditions (25°C, 55–65% humidity, and a 12:12 h light–dark cycle).

### Dietary manipulations

#### Standard medium

8.6% cornmeal, 1.5% yeast extract (SRL 34266), 5.1% dextrose (SRL 51758), 2.5% sucrose (SRL 90701), and 0.6 % agar (SRL 24970) with 1% propionic acid and 0.1% nipagin (Alpha Aesar A14289).

#### Ad libitum (AL) diet

AL diet comprised of Yeast Extract (5%), corn meal (8.6%), Sucrose (5%), Agar (0.46%), Acid mix (Propionic acid: Orthophosphoric acid)(1%).

#### Dietary restriction (DR) diet

Yeast Extract (0.25%); Corn meal (8.6%); Sucrose (5%); Agar (0.46%); 10 ml of Acid Mix (Propionic acid: Orthophosphoric acid) (1%).

#### Normal diet, high sugar diet, high fat diet and starvation medium

For experiments to examine expression of miR-375 in high sugar diet and high fat diet, the regular diet (ND): agar 20 g/L, sucrose 80 g/L, active dry yeast 5 g/L, calcium chloride dihydrate 1.6 g/L, ferrous sulfate heptahydrate 1.6 g/L, sodium potassium tartrate tetrahydrate 8 g/L, sodium chloride 0.5 g/L, manganese chloride tetrahydrate 0.5 g/L, Methylparaben (Methyl 4-hydroxybenzoate) 5.3 mL/L. High-fat diet (HFD): Normal diet supplemented with 5 % coconut oil. High-sugar diet (HSD): standard diet supplemented with 300mM Dextrose. 2-3-day-old wild-type^11^. Starvation medium was prepared by mixing1.5% agarose in Phosphate Buffered Saline (PBS).

### Human participants

The clinical study was conducted in accordance with guidelines approved by the institutional review committees at Central University of Kerala (IHEC /CUK/2022/33) and Shiv Nadar Institution of Eminence (SNIoE/2024/0020), with written informed consent from participants. The samples used for quantitative real-time RT-PCR were from participants in a randomized controlled trial conducted in Kerala ^31^. Serum samples were collected at baseline and after 6 months of caloric restriction for RT-PCR and after 12 months for biochemical and anthropometric parameters from 10 participants. The biochemical and anthropometric parameters were measured from the same individuals. However, only 5 of the pre-CR and post-CR samples used for total RNA isolation were from the same individuals. This issue arose due to non-compliance with the CR regimen for the initial 5 IIFG individuals. The characteristics of the participants are listed in the Extended Supplementary Data Table 1.

### RNA extraction and real-time PCR

Total RNA was extracted using the RNAiso (Takara Inc.) using protocols described in our previous studies^3, 32^. For experiments requiring head and body tissue RNA preparation, the head and body tissues were dissected and frozen in RNAiso prior to processing. To ensure accurate miRNA expression analysis by quantitative RT-PCR, we either added 15 fmol of synthetic miRNA cel-miR-39 to the lysate before RNA isolation, or utilized *snu 442* (*Drosophila* RNA) or *U6 snRNA* (Human samples) as normalization controls. This exogenous miRNA (spike-in) served as a quality control for the technical process. cDNA was synthesized with Superscript III-IV reverse transcriptase as per the manufacturer’s instructions. RT-PCR analysis was performed with a TaqMan miRNA assay as per the manufacturer’s instructions and as described in our previous studies^33^.

### Survival analysis

All experimental flies were backcrossed into a common genetic background for at least four generations to minimize background effects. All experiments were performed with flies that were allowed 48 h to mate after emerging as adults. On the third day after eclosion, flies were anesthetized with carbon dioxide, sorted, and distributed between different dietary regimes for experiments. Around 20 flies were transferred to each vial. For longevity assay, live flies were transferred to fresh medium every 2 days and counted every alternate day until no flies remained. At least 100-150 flies per condition were used per experiment and at least two experiments were performed for each genotype. Flies were transferred to fresh food every 2-3 days, and mortality was scored at each transfer until all flies were dead. Dietary restriction (DR) and ad libitum (AL) feeding conditions were implemented using media differing in yeast concentration, as our previous study ^3^. The survival data was plotted as Kaplan-Meier survival curves. Statistical significance between groups was assessed using the log-rank (Mantel-Cox) test. Median and maximum lifespans were calculated for each cohort. All statistical analyses were performed using GraphPad Prism (11.0), with p<0.05 considered statistically significant.

### Stress regime

2-3-day-old flies were sorted, exposed to either an AL or a DR diet for 20 days, and subjected to a short variable stress (SVS) regimen that is a slight variation of the method described in our previous study^26^. The flies exposed to the AL ± RU-486 or DR ± RU-486 diet were transferred to vials containing 10 flies each. Flies were exposed to 37°C for 30 minutes, fasted for 8 hours, socially isolated in individual 14-ml tubes for 18 hours, and introduced to a -5°C ice-water bath for 2 rounds of cold shock, each for 10 minutes. Flies were then allowed to completely recover from cold anesthesia before being used for the behavioral tests.

### Sucrose preference test (SPT)

The sucrose preference test (SPT). The sucrose preference test was performed as described in our previous study^26^ Flies that were exposed to the stress regime were transferred to empty vials in groups of 10 and fasted for 1.5 hours to allow them to develop an appetite. We then replaced the cotton plugs with sponge caps containing two holes. We introduced two capillaries through these sponge caps: one containing 5 µL of autoclaved RO water coloured with blue food dye, and one containing 5% sucrose solution coloured with red food dye. Flies were then allowed to consume both liquids for 3 hours. A control vial without flies was kept to account for evaporative loss. After 3 hours, the capillaries were removed, and the remaining liquid was measured with a Vernier calliper. All vials were kept at 24°C and 50% RH. Assays were performed during the daytime of their circadian cycle. The Sucrose preference index was calculated using the following formula: Preference Index = (Sucrose consumed per fly - water consumed per fly)/total liquid consumed per fly

### Forced swimming test (FST)

SVS-regime-exposed flies that were pre-fed an AL or DR diet were individually placed in 40-mm Petri dishes containing 4 mL of 0.08% SDS to prevent flight, and their swimming activity was video-recorded until complete immobility. Videos were analyzed to determine the latency to first immobility^26^. Following the assay, flies were transferred onto blotting paper to assess locomotor ability; only flies exhibiting normal walking behavior were included in the analysis.

### Open Field Test (OFT)

AL- and DR-fed stressed flies were housed in 14-mL polystyrene tubes, allowed 15 min recovery and 2 min acclimatization, and video-recorded for 5 min in a novel arena. Locomotor activity was quantified as total distance traveled using MATLAB-based DLTdv8 software^34^.

### Glycogen assay

3-5 days old Adult flies were fed an AL or DR diet for 20 days and then processed for analysis by previously published methods^35^.

### Cell culture and Luciferase assay

Kc167 cells were maintained at 25°C and transfected with Tub GAL4, pUAST attB or pri-miR-375 pUASTattB, psichek 3 plasmid with the predicted miR-375 binding site or its mutant^36^. We performed transfection using Lipofectamine 3000 (Thermo Fisher Scientific, USA) according to the manufacturer’s protocol. Luciferase activity was measured using a Victor Nivo multimode plate reader (Revvity PerkinElmer).

### Immunostaining

Immunostaining was performed as described in our previous study^3^. Briefly, *FB> UAS mIR-375* flies were used for detection of Timeless protein in adult fat tissue.

### Survivability assay

The survival curves were generated by the Kaplan-Meier method for all lifespan experiments using the *Online Application for the Survival Analysis of lifespan assays* (OASIS) and GraphPad Prism, and the p-values were calculated using the log-rank (Mantel-Cox) test^37^. All experiments were performed with flies that were allowed 48 h to mate after emerging as adults. On the third day after eclosion, flies were anesthetized with carbon dioxide, sorted, and distributed between different dietary regimes for experiments. Around 20 flies were transferred to each vial. For the longevity assay, live flies were transferred to fresh medium every 3 days and counted every alternate day until no flies remained.

### Metabolomics

GC-MS analysis was performed at the University of Utah core facility with an Agilent 5977b GC-MS MSD-HES fit with an Agilent 7693A automatic liquid sampler. Dried samples were suspended in 40 µL of a 40 mg/mL O-methoxylamine hydrochloride (MOX) (MP Bio #155405) in dry pyridine (EMD Millipore #PX2012-7) and incubated for one hour at 37 °C in a sand bath. 25 µL of this solution was added to auto sampler vials. 60 µL of N-methyl-N-trimethylsilyltrifluoracetamide (MSTFA with 1% TMCS, Thermo #TS48913) was added automatically via the auto sampler and incubated for 30 minutes at 37 °C. After incubation, samples were vortexed and 1 µL of the prepared sample was injected into the gas chromatograph inlet in the split mode with the inlet temperature held at 250 °C. A 10:1 split ratio was used for analysis for the majority of metabolites. Any metabolites that saturated the instrument at the 10:1 split were analyzed at a 50:1 split ratio. The gas chromatograph had an initial temperature of 60 °C for one minute followed by a 10 °C/min ramp to 325 °C and a hold time of 10 minutes. A 30-meter Agilent Zorbax DB-5MS with 10 m Duraguard capillary column was employed for chromatographic separation. Helium was used as the carrier gas at a rate of 1 mL/min. Below is a description of the two step derivatization process used to convert non-volatile metabolites to a volatile form amenable to GC-MS.

Data were collected using MassHunter software (Agilent). Metabolites were identified and their peak area was recorded using MassHunter Quant. This data was transferred to an Excel spreadsheet, and metabolite identity was established using a combination of an in-house metabolite library developed using pure purchased standards, the NIST library, and the Fiehn library. Data were analyzed using in-house software to prepare for analysis by the MetaboAnalyst software tool.

### Statistical analysis

Statistical analysis was performed using GraphPad Prism 10 or 11, OASIS, and Microsoft Excel. The sample numbers were determined empirically. Survival curves were compared using the log-rank test, and in figures with multiple comparisons, p-values were calculated after applying Bonferroni’s correction and noted in the figure legends and Tables. All survival and lifespan graphs show two repeats with cohorts of 150-200 female flies per genotype, with 20 flies per vial. All RT-PCR analyses were performed with three independent biological replicates and two technical replicates per biological replicate; individual data points were plotted in all graphs. Other details of statistical analysis can be found in the figure legends. Statistical significance was set at p <0.05. For analysis of human data, within-group changes from baseline (Pre) to post-intervention (Post) in the CR group were evaluated using two-tailed paired *t*-tests. Parameters exhibiting zero within-subject variation across all participants were summarized descriptively and excluded from inferential hypothesis testing. To control for multiple comparisons across the 18 varying clinical parameters, raw *p*-values were adjusted using the two-stage linear step-up False Discovery Rate (FDR) procedure of Benjamini, Krieger, and Yekutieli with a desired FDR (*Q*) of 5% (discovery threshold: *p* < 0.0043).

Metabolomic datasets were analyzed using MetaboAnalyst 5.0. Data was analyzed using one-factor statistical analysis. Raw peak intensities were entered in rows. Data were then normalized to the median and autoscaled. The variance filter was set at 5% Mean Absolute Deviation (MAD), and the Abundance filter was set at 0% Median Intensity Value. Principal Component Analysis (PCA) was performed, and the scores plot was obtained. The volcano plot was generated using the same parameters. All lifespan results were repeated at least twice to confirm reproducibility. Bar graphs are drawn as mean and s.d. Statistical significance is shown by \**P* < 0.05; \*\**P* < 0.01; \*\*\**P* < 0.001; \*\*\*\**P* < 0.0001.

## Acknowledgements

We thank the Fly Facility at the Department of Life Sciences, Shiv Nadar Institution of Eminence, for their continuous support. Sakshi Bansal and Haseeb Ul Arfin for their support during the initial stages of this study. We thank Dr. Neelesh N. Dahanukar for performing statistical analysis on clinical samples. The authors acknowledge Jeffrey C. Price for the anti-Timeless antibody and Pankaj Kapahi, Scot Pletcher, and David Walker for *Drosophila* lines. Metabolomics analysis was performed at the Metabolomics Core Facility at the University of Utah. Mass spectrometry equipment at the University of Utah was obtained through NCRR Shared Instrumentation Grant 1S10OD016232-01, 1S10OD018210-01A1 and 1S10OD021505-01. We thank the NIH Common Fund’s National Metabolomics Data Repository (NMDR) that is supported by NIH U2C-DK119886 and OT2-OD030544 grants. We thank the Bloomington *Drosophila* Stock Center (NIH P40OD018537) and VDRC for providing fly stocks, as well as Flybase (NIH5U41HG000739) and the Drosophila Genomics Resource Center, supported by NIH grant 2P40OD010949, for the cell line and plasmids. This research was supported by the DBT/Wellcome Trust India Alliance Fellowship/Grant [grant number IA/I(S)/17/1/503085] and SERB-CRG grant [grant number CRG/2023/007491] to G.C., DBT/Wellcome Trust India Alliance Fellowship [grant number IA/CPHE/17/1/503345] awarded to E.M., Shiv Nadar Institution of Eminence fellowship to A.K and S.M and CSIR-UGC fellowship to M. A.

---

**Table S1.** Pairwise competition between the variables for CR and IIGF groups using a t-test.

| **Variable** | **Discovery (Q=5%)** | **Mean Change (95% CI)** | **P** | **Corrected P (Benjamini and Hochberg)** |
|---|---|---|---|---|
| Basal Metabolic Rate (BMR) | No | -564.7 to -22.10 | 0.0370 | 0.8140 |
| Fasting glucose | Yes | -21.63 to -6.534 | 0.0022 | 0.0484 |
| 30-minutes glucose | No | -38.79 to 9.195 | 0.1964 | 1.0000 |
| 2-hour-glucose | No | -16.19 to 17.99 | 0.9078 | 1.0000 |
| Total Cholesterol | No | -12.90 to 20.90 | 0.6053 | 1.0000 |
| Triglyceride | No | -37.31 to 98.51 | 0.3347 | 1.0000 |
| HDL | No | -4.432 to 11.43 | 0.3443 | 1.0000 |
| LDL | No | 6.029 to 40.97 | 0.0140 | 0.3080 |
| VLDL | No | -9.226 to 15.83 | 0.5659 | 1.0000 |
| Insulin PP | No | -22.01 to 16.05 | 0.7313 | 1.0000 |
| Insulin fasting | No | 0.4620 to 10.62 | 0.0357 | 0.7854 |
| Weight | No | -8.931 to 0.1710 | 0.0574 | 1.0000 |
| Waist circumference | No | -7.829 to 3.029 | 0.3434 | 1.0000 |
| Hip circumference | No | -15.77 to -2.628 | 0.0114 | 0.2508 |
| Body mass index (BMI) | No | -3.535 to 0.4551 | 0.1147 | 1.0000 |
| Fat percentage (%) | No | -3.635 to 2.095 | 0.5582 | 1.0000 |
| Muscle mass (kg) | No | -3.859 to 0.05880 | 0.0559 | 1.0000 |
| Total bone weight | No | -3.622 to -0.6584 | 0.0097 | 0.2134 |

Raw p-values were calculated via two-tailed paired t-tests (or ratio paired t-tests) and adjusted across the 22 varying parameters using the two-stage linear step-up FDR method of Benjamini, Krieger, and Yekutieli (Q = 5%; discovery threshold p < 0.0043).

**Table S2.** *Drosophila melanogaster* lines used in the study.

| **Stock** | **Genotype** | **Source/Stock No.** | **Figure** |
|---|---|---|---|
| *UAS pri-miR-375 (1)* | *w[\*]; P{y[+t7.7] w[+mC]=UAS-mir-375.S}attP2/TM3, Sb[1] Ser[1]* | BDSC 59917 | 1, 3. 4 |
| *UAS pri miR-375 (2)* | *w[\*]; P{y[+t7.7] w[+mC]=UAS-mir-375.S}attP16/CyO* | BDSC 59916 | 4 |
| *UAS miR-375 sponge* | *w[\*]; P{y[+t7.7] w[+mC]=UAS-mCherry.mir-375.sponge.V2}attP40; P{y[+t7.7] w[+mC]=UAS-mCherry.mir-375.sponge.V2}attP2* | BDSC 61436 | 2, 3, 4 |
| *UAS timeless (1)* | *w[\*]; P{w[+mC]=UAS-tim.Y}2-1/CyO* | BDSC 80686 | 4 |
| *UAS timeless (2)* | *w[\*]; M{w[+mC]=UAS-tim.s}ZH-86Fb/TM6C, Sb[1]* | BDSC 80690 | 4 |
| *UAS timeless<sup>RNAi</sup>* | *y[1] v[1]; P{y[+t7.7] v[+t1.8]= TRiP.HMS02031} attP40* | BDSC 40864 | 4 |
| *miR-375<sup>def1</sup>* | *w[1118]; Df(2L)ED105, P{w[+mW.Scer\FRT.hs3]=3’.RS5+3.3’}ED105/SM6a* | BDSC 24118 | 2 |
| *miR-375<sup>def2</sup>* | *w[1118]; Df(2L)ED94, P{w[+mW.Scer\FRT.hs3]=3’.RS5+3.3’}ED94/SM6a* | BDSC 8908 | 2 |
| *miR-375<sup>KO</sup>* | *w[\*]; TI{w[+mW.hs]=GAL4}mir-375[KO]/CyO, P{w[+mC]=GAL4-twi.G}2.2, P{UAS-2xEGFP}AH2.2* | BDSC 58931 | 2 |
| *UAS GlyS<sup>RNAi</sup>* | *y[1] sc[\*] v[1] sev[21]; P{y[+t7.7] v[+t1.8]=TRiP.HMS00868}attP2* | BDSC 31676 | S |
| *UAS Glys* | *w<sup>1118</sup>; +; P{UAS-hMGS.wt} / MKRS (or TM3, Sb)* | Subramaniam Ganesh | S6 |
| *bmm* | *y[1] w[67c23]; P{y[+mDint2] w[+mC]=EPgy2}bmm[EY06577]* | BDSC 15828 | 1 |
| *sk2* | *y[1] w[67c23]; P{y[+mDint2] w[BR.E.BR]=SUPor-P}Sk2[KG05894] ry[506]* | BDSC 14133 | 1 |
| *3X ElavGS* | *P{elav-Switch.O}GS −1A; P{elav-Switch.O}GS-3A, P{elav-Switch.O} GSG301* | Scott Pletcher | 1, 2, 3 |
| *S106 (FB GS)* | *w[1118]; P{w[+mW.hs]=Switch1}106* | BDSC 8151 | 1, 2, 3, 4 |
| *TIGS-2* | *w\*; +/+; [P{Switch}TIGS-2] / +* | David Walker/L. Seroude | 1, 2, 3 |
| *Muscle GS (MuGS)* | *w[\*]; P{w[+mW.hs]=Switch2}GSG10278-1* | BDSC 59937 | 1 |
| *clk<sup>jrk</sup>* | *Clk[Jrk]* | BDSC 80927 | 5 |
| *Wild type or w<sup>1118</sup>* | *w<sup>1118</sup>* | BDSC 5905 | 1, 4, 5, S1, S6 |
| *Actin GS* | *Act5C-GS-GAL4 (w; P{Act5C(FRT)GAL4.Switch. PR} 255B)* | Pankaj Kapahi | 1, 3, S1, S4 |

**Table S3.**
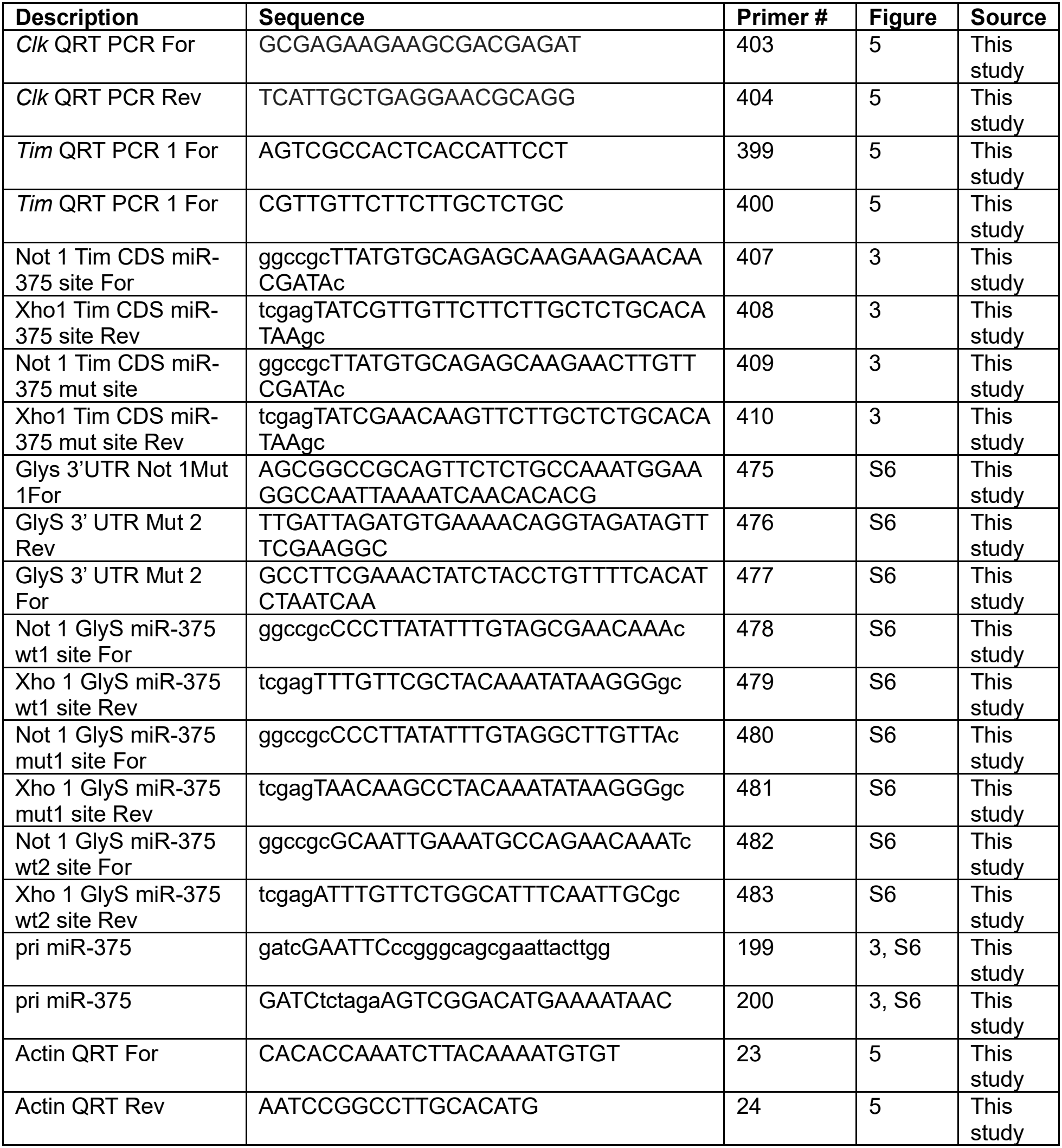
Primers used in the study.

**Table S4.** Lifespan analysis of Actin GS> UAS pri mir-375, 3XElavGS> UAS pri miR-375, FB GS> UAS pri miR-375, TIGS> UAS pri-miR-375 and MuGS>UAS pri miR-375 lines under Ad libitum (AL) and Dietary restriction (DR) conditions.

|  | **Lifespan (Days)** |  | **p value\*** | **χ<sup>2</sup>** |
|---|---|---|---|---|
| Experiment 1 | Maximum (Number of flies) | Median |  |  |
| *Actin GS> UAS pri miR-375 AL-RU* | 54 (145) | 38 | <0.0001 | 174.5 |
| *Actin GS> UAS pri miR-375 DR-RU* | 96 (160) | 68 |  |  |
| *Actin GS> UAS pri miR-375 AL+RU* | 44 (157) | 30 | <0.0001 | 208.6 |
| *Actin GS> UAS pri miR-375 DR+RU* | 76 (120) | 52 |  |  |
| *Actin GS> UAS pri miR-375 AL-RU* | 54 (145) | 38 | <0.0001 | 103.8 |
| *Actin GS> UAS pri miR-375 AL+RU* | 44 (157) | 30 |  |  |
| *Actin GS> UAS pri miR-375 DR-RU* | 96 (160) | 68 | <0.0001 | 41.04 |
| *Actin GS> UAS pri miR-375 DR+RU* | 76 (120) | 52 |  |  |
| Experiment 2 |  |  |  |  |
| *Actin GS> UAS pri miR-375 AL-RU* | 56 (160) | 42 | <0.0001 | 156.7 |
| *Actin GS> UAS pri miR-375 DR-RU* | 96 (160) | 62 |  |  |
| *Actin GS> UAS pri miR-375 AL+RU* | 44 (138) | 30 | <0.0001 | 164.6 |
| *Actin GS> UAS pri miR-375 DR+RU* | 84 (114) | 54 |  |  |
| *Actin GS> UAS pri miR-375 AL-RU* | 56 (160) | 42 | <0.0001 | 118.5 |
| *Actin GS> UAS pri miR-375 AL+RU* | 44 (138) | 30 |  |  |
| *Actin GS> UAS pri miR-375 DR-RU* | 96 (160) | 62 | <0.0001 | 23.56 |
| *Actin GS> UAS pri miR-375 DR+RU* | 84 (114) | 54 |  |  |
| Experiment 1 |  |  |  |  |
| *3X ElavGS> UAS pri miR-375 AL-RU* | 64 (135) | 32 | <0.0001 | 20.46 |
| *3X ElavGS> UAS pri miR-375 DR-RU* | 64 (115) | 40 |  |  |
| *3X ElavGS> UAS pri miR-375 AL+RU* | 52 (124) | 30 | 0.5020 | 0.4508 |
| *3X Elav GS> UAS pri miR-375 DR+RU* | 54 (128) | 30 |  |  |
| *3X ElavGS> UAS pri miR-375 AL-RU* | 64 (135) | 32 | 0.0097 | 6.69 |
| *3X ElavGS> UAS pri miR-375 AL+RU* | 52 (124) | 30 |  |  |
| *3X ElavGS> UAS pri miR-375 DR-RU* | 64 (115) | 40 | <0.0001 | 41.39 |
| *3X Elav GS> UAS pri miR-375 DR+RU* | 54 (128) | 30 |  |  |
| Experiment 2 |  |  |  |  |
| *3X ElavGS> UAS pri miR-375 AL-RU* | 60 (134) | 30 | <0.0001 | 17.08 |
| *3X ElavGS> UAS pri miR-375 DR-RU* | 62 (113) | 40 |  |  |
| *3X ElavGS> UAS pri miR-375 AL+RU* | 48 (138) | 27 | 0.1318 | 2.272 |
| *3x Elav GS> UAS pri miR-375 DR+RU* | 58 (117) | 28 |  |  |
| *3X ElavGS> UAS pri miR-375 AL-RU* | 60 (134) | 27 | 0.0008 | 11.31 |
| *3X ElavGS> UAS pri miR-375 AL+RU* | 48 (138) | 30 |  |  |
| *3X ElavGS> UAS pri miR-375 DR-RU* | 62 (113) | 40 | <0.0001 | 37.17 |
| *3X Elav GS> UAS pri miR-375 DR+RU* | 58 (117) | 28 |  |  |
| Experiment 1 |  |  |  |  |
| *FB GS> UAS pri miR-375 AL-RU* | 78 (119) | 40 | <0.0001 | 17.14 |
| *FB GS> UAS pri miR-375 DR-RU* | 106 (174) | 46 |  |  |
| *FB GS> UAS pri miR-375 AL+RU* | 82(119) | 40 | 0.0126 | 4.314 |
| *FB GS> UAS pri miR-375 DR+RU* | 86(179) | 32 |  |  |
| *FB GS> UAS pri miR-375 AL-RU* | 78(119) | 40 | 0.1886 | 1.728 |
| *FB GS> UAS pri miR-375 AL+RU* | 82(119) | 40 |  |  |
| *FB GS> UAS pri miR-375 DR-RU* | 106(174) | 46 | <0.0001 | 49.86 |
| *FB GS> UAS pri miR-375 DR+RU* | 86(179) | 32 |  |  |
| Experiment 2 |  |  |  |  |
| *FB GS> UAS pri miR-375 AL-RU* | 90 (143) | 40 | <0.0001 | 16.65 |
| *FB GS> UAS pri miR-375 DR-RU* | 100 (170) | 42 |  |  |
| *FB GS> UAS pri miR-375 AL+RU* | 86 (109) | 42 | 0.0680 | 3.330 |
| *FB GS> UAS pri miR-375 DR+RU* | 84 (175) | 38 |  |  |
| *FB GS> UAS pri miR-375 AL-RU* | 90 (143) | 40 | 0.1510 | 2.032 |
| *FB GS> UAS pri miR-375 AL+RU* | 86 (109) | 42 |  |  |
| *FB GS> UAS pri miR-375 DR-RU* | 100 (170) | 42 | <0.0001 | 22.07 |
| *FB GS> UAS pri miR-375 DR+RU* | 84 (175) | 38 |  |  |
| Experiment 1 |  |  |  |  |
| *TI GS> UAS pri miR-375 AL-RU* | 52 (132) | 32 | <0.0001 | 94.98 |
| *TI GS> UAS pri miR-375 DR-RU* | 90 (243) | 44 |  |  |
| *TI GS> UAS pri miR-375 AL+RU* | 50 (101) | 30 | <0.0001 | 140.32 |
| *TI GS> UAS pri miR-375 DR+RU* | 92 (199) | 46 |  |  |
| *TI GS> UAS pri miR-375 AL-RU* | 52 (132) | 32 | 0.0063 | 9.46 |
| *TI GS> UAS pri miR-375 AL+RU* | 50 (101) | 30 |  |  |
| *TI GS> UAS pri miR-375 DR-RU* | 90 (243) | 44 | 0.0011 | 12.73 |
| *TI GS> UAS pri miR-375 DR+RU* | 92 (199) | 46 |  |  |
| Experiment 2 |  |  |  |  |
| *TI GS> UAS pri miR-375 AL-RU* | 84 (156) | 36 | <0.0001 | 22.26 |
| *TI GS> UAS pri miR-375 DR-RU* | 92 (135) | 54 |  |  |
| *TI GS> UAS pri miR-375 AL+RU* | 78 (210) | 36 | <0.0001 | 60.89 |
| *TI GS> UAS pri miR-375 DR+RU* | 102 (166) | 48 |  |  |
| *TI GS> UAS pri miR-375 AL-RU* | 84 (156) | 36 | 0.0211 | 0.0633 |
| *TI GS> UAS pri miR-375 AL+RU* | 78 (210) | 36 |  |  |
| *TI GS> UAS pri miR-375 DR-RU* | 92 (135) | 54 | 1 | 0.41 |
| *TI GS> UAS pri miR-375 DR+RU* | 102 (166) | 48 |  |  |
| Experiment 1 |  |  |  |  |
| *MuGS> UAS pri miR-375 AL-RU* | 52 (157) | 24 | <0.0001 | 192.1 |
| *MuGS> UAS pri miR-375 DR-RU* | 94 (132) | 56 |  |  |
| *MuGS> UAS pri miR-375 AL+RU* | 46 (151) | 20 | <0.0001 | 161.9 |
| *MuGS> UAS pri miR-375 DR+RU* | 70 (151) | 44 |  |  |
| *MuGS> UAS pri miR-375 AL-RU* | 52 (157) | 24 | 0.0004 | 12.33 |
| *MuGS> UAS pri miR-375 AL+RU* | 46 (151) | 20 |  |  |
| *MuGS> UAS pri miR-375 DR-RU* | 94 (132) | 56 | <0.0001 | 42.18 |
| *MuGS> UAS pri miR-375 DR+RU* | 70 (151) | 44 |  |  |
| *Experiment 2* |  |  |  |  |
| *MuGS> UAS pri miR-375 AL-RU* | 56 (154) | 26 | <0.0001 | 173.9 |
| *MuGS> UAS pri miR-375 DR-RU* | 94 (153) | 54 |  |  |
| *MuGS> UAS pri miR-375 AL+RU* | 46 (160) | 18 | <0.0001 | 174.6 |
| *MuGS> UAS pri miR-375 DR+RU* | 74 (145) | 42 |  |  |
| *MuGS> UAS pri miR-375 AL-RU* | 56 (154) | 26 | <0.0001 | 34.60 |
| *MuGS> UAS pri miR-375 AL+RU* | 46 (160) | 18 |  |  |
| *MuGS> UAS pri miR-375 DR-RU* | 94 (153) | 54 | <0.0001 | 48.67 |
| *MuGS> UAS pri miR-375 DR+RU* | 74 (145) | 42 |  |  |

\* For statistical comparison of survival curves, *p*-values and c<sup>2</sup> were calculated with the log-rank test. *p*-Value calculated after applying Bonferroni correction.RU; RU-486, AL; ad libitum; DR, Dietary restriction

**Table S5.**
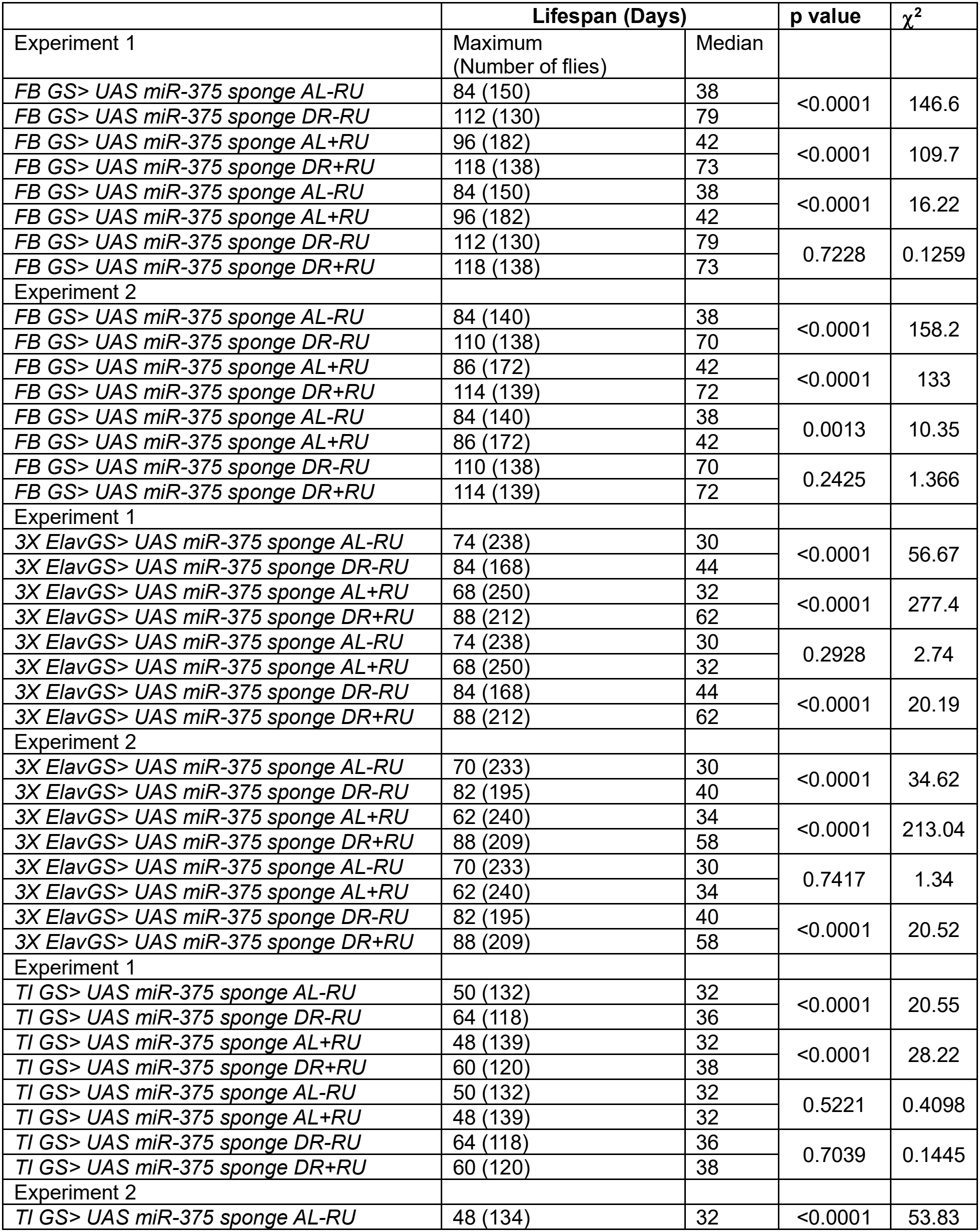
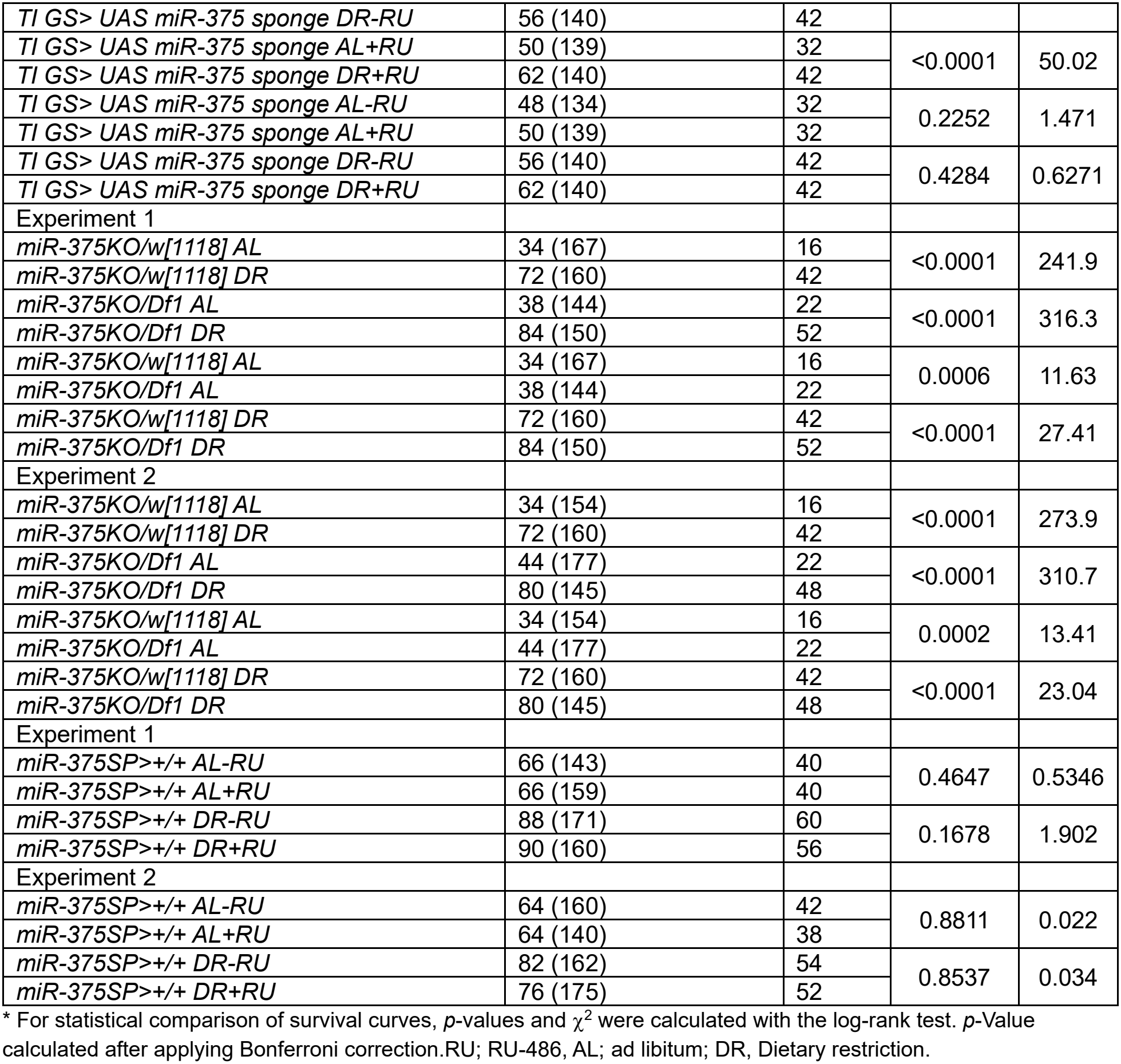
Lifespan analysis of FB GS> miR-375 sponge, 3XElavGS> UAS miR-375 sponge, FB GS> UAS pri miR-375, TIGS> UAS pri-miR-375 and MuGS>UAS pri miR-375 lines under Ad libitum (AL) and Dietary restriction (DR) conditions.

|  | **Lifespan (Days)** |  | **p value** | **χ<sup>2</sup>** |
| Experiment 1 | Maximum<br>(Number of flies) | Median |  |  |
|---|---|---|---|---|
| *FB GS> UAS miR-375 sponge AL-RU* | 84 (150) | 38 | <0.0001 | 146.6 |
| *FB GS> UAS miR-375 sponge DR-RU* | 112 (130) | 79 |  |  |
| *FB GS> UAS miR-375 sponge AL+RU* | 96 (182) | 42 | <0.0001 | 109.7 |
| *FB GS> UAS miR-375 sponge DR+RU* | 118 (138) | 73 |  |  |
| *FB GS> UAS miR-375 sponge AL-RU* | 84 (150) | 38 | <0.0001 | 16.22 |
| *FB GS> UAS miR-375 sponge AL+RU* | 96 (182) | 42 |  |  |
| *FB GS> UAS miR-375 sponge DR-RU* | 112 (130) | 79 | 0.7228 | 0.1259 |
| *FB GS> UAS miR-375 sponge DR+RU* | 118 (138) | 73 |  |  |
| Experiment 2 |  |  |  |  |
| *FB GS> UAS miR-375 sponge AL-RU* | 84 (140) | 38 | <0.0001 | 158.2 |
| *FB GS> UAS miR-375 sponge DR-RU* | 110 (138) | 70 |  |  |
| *FB GS> UAS miR-375 sponge AL+RU* | 86 (172) | 42 | <0.0001 | 133 |
| *FB GS> UAS miR-375 sponge DR+RU* | 114 (139) | 72 |  |  |
| *FB GS> UAS miR-375 sponge AL-RU* | 84 (140) | 38 | 0.0013 | 10.35 |
| *FB GS> UAS miR-375 sponge AL+RU* | 86 (172) | 42 |  |  |
| *FB GS> UAS miR-375 sponge DR-RU* | 110 (138) | 70 | 0.2425 | 1.366 |
| *FB GS> UAS miR-375 sponge DR+RU* | 114 (139) | 72 |  |  |
| Experiment 1 |  |  |  |  |
| *3X ElavGS> UAS miR-375 sponge AL-RU* | 74 (238) | 30 | <0.0001 | 56.67 |
| *3X ElavGS> UAS miR-375 sponge DR-RU* | 84 (168) | 44 |  |  |
| *3X ElavGS> UAS miR-375 sponge AL+RU* | 68 (250) | 32 | <0.0001 | 277.4 |
| *3X ElavGS> UAS miR-375 sponge DR+RU* | 88 (212) | 62 |  |  |
| *3X ElavGS> UAS miR-375 sponge AL-RU* | 74 (238) | 30 | 0.2928 | 2.74 |
| *3X ElavGS> UAS miR-375 sponge AL+RU* | 68 (250) | 32 |  |  |
| *3X ElavGS> UAS miR-375 sponge DR-RU* | 84 (168) | 44 | <0.0001 | 20.19 |
| *3X ElavGS> UAS miR-375 sponge DR+RU* | 88 (212) | 62 |  |  |
| Experiment 2 |  |  |  |  |
| *3X ElavGS> UAS miR-375 sponge AL-RU* | 70 (233) | 30 | <0.0001 | 34.62 |
| *3X ElavGS> UAS miR-375 sponge DR-RU* | 82 (195) | 40 |  |  |
| *3X ElavGS> UAS miR-375 sponge AL+RU* | 62 (240) | 34 | <0.0001 | 213.04 |
| *3X ElavGS> UAS miR-375 sponge DR+RU* | 88 (209) | 58 |  |  |
| *3X ElavGS> UAS miR-375 sponge AL-RU* | 70 (233) | 30 | 0.7417 | 1.34 |
| *3X ElavGS> UAS miR-375 sponge AL+RU* | 62 (240) | 34 |  |  |
| *3X ElavGS> UAS miR-375 sponge DR-RU* | 82 (195) | 40 | <0.0001 | 20.52 |
| *3X ElavGS> UAS miR-375 sponge DR+RU* | 88 (209) | 58 |  |  |
| Experiment 1 |  |  |  |  |
| *TI GS> UAS miR-375 sponge AL-RU* | 50 (132) | 32 | <0.0001 | 20.55 |
| *TI GS> UAS miR-375 sponge DR-RU* | 64 (118) | 36 |  |  |
| *TI GS> UAS miR-375 sponge AL+RU* | 48 (139) | 32 | <0.0001 | 28.22 |
| *TI GS> UAS miR-375 sponge DR+RU* | 60 (120) | 38 |  |  |
| *TI GS> UAS miR-375 sponge AL-RU* | 50 (132) | 32 | 0.5221 | 0.4098 |
| *TI GS> UAS miR-375 sponge AL+RU* | 48 (139) | 32 |  |  |
| *TI GS> UAS miR-375 sponge DR-RU* | 64 (118) | 36 | 0.7039 | 0.1445 |
| *TI GS> UAS miR-375 sponge DR+RU* | 60 (120) | 38 |  |  |
| Experiment 2 |  |  |  |  |
| *TI GS> UAS miR-375 sponge AL-RU* | 48 (134) | 32 | <0.0001 | 53.83 |
| *TI GS> UAS miR-375 sponge DR-RU* | 56 (140) | 42 |  |  |
| *TI GS> UAS miR-375 sponge AL+RU* | 50 (139) | 32 | <0.0001 | 50.02 |
| *TI GS> UAS miR-375 sponge DR+RU* | 62 (140) | 42 |  |  |
| *TI GS> UAS miR-375 sponge AL-RU* | 48 (134) | 32 | 0.2252 | 1.471 |
| *TI GS> UAS miR-375 sponge AL+RU* | 50 (139) | 32 |  |  |
| *TI GS> UAS miR-375 sponge DR-RU* | 56 (140) | 42 | 0.4284 | 0.6271 |
| *TI GS> UAS miR-375 sponge DR+RU* | 62 (140) | 42 |  |  |
| Experiment 1 |  |  |  |  |
| *miR-375KO/w[1118] AL* | 34 (167) | 16 | <0.0001 | 241.9 |
| *miR-375KO/w[1118] DR* | 72 (160) | 42 |  |  |
| *miR-375KO/Df1 AL* | 38 (144) | 22 | <0.0001 | 316.3 |
| *miR-375KO/Df1 DR* | 84 (150) | 52 |  |  |
| *miR-375KO/w[1118] AL* | 34 (167) | 16 | 0.0006 | 11.63 |
| *miR-375KO/Df1 AL* | 38 (144) | 22 |  |  |
| *miR-375KO/w[1118] DR* | 72 (160) | 42 | <0.0001 | 27.41 |
| *miR-375KO/Df1 DR* | 84 (150) | 52 |  |  |
| Experiment 2 |  |  |  |  |
| *miR-375KO/w[1118] AL* | 34 (154) | 16 | <0.0001 | 273.9 |
| *miR-375KO/w[1118] DR* | 72 (160) | 42 |  |  |
| *miR-375KO/Df1 AL* | 44 (177) | 22 | <0.0001 | 310.7 |
| *miR-375KO/Df1 DR* | 80 (145) | 48 |  |  |
| *miR-375KO/w[1118] AL* | 34 (154) | 16 | 0.0002 | 13.41 |
| *miR-375KO/Df1 AL* | 44 (177) | 22 |  |  |
| *miR-375KO/w[1118] DR* | 72 (160) | 42 | <0.0001 | 23.04 |
| *miR-375KO/Df1 DR* | 80 (145) | 48 |  |  |
| Experiment 1 |  |  |  |  |
| *miR-375SP>+/+ AL-RU* | 66 (143) | 40 | 0.4647 | 0.5346 |
| *miR-375SP>+/+ AL+RU* | 66 (159) | 40 |  |  |
| *miR-375SP>+/+ DR-RU* | 88 (171) | 60 | 0.1678 | 1.902 |
| *miR-375SP>+/+ DR+RU* | 90 (160) | 56 |  |  |
| Experiment 2 |  |  |  |  |
| *miR-375SP>+/+ AL-RU* | 64 (160) | 42 | 0.8811 | 0.022 |
| *miR-375SP>+/+ AL+RU* | 64 (140) | 38 |  |  |
| *miR-375SP>+/+ DR-RU* | 82 (162) | 54 | 0.8537 | 0.034 |
| *miR-375SP>+/+ DR+RU* | 76 (175) | 52 |  |  |

\* For statistical comparison of survival curves, *p*-values and χ<sup>2</sup> were calculated with the log-rank test. *p*-Value calculated after applying Bonferroni correction.RU; RU-486, AL; ad libitum; DR, Dietary restriction.

**Table S6.** Survivability of strains upon starvation used in Figures 4 and S3.

|  | **Survivability upon starvation (Hours)** |  | **p value** | **χ<sup>2</sup>** |
|  | Maximum (Number of flies) | Median |  |  |
|---|---|---|---|---|
| Experiment 1 |  |  |  |  |
| *FB GS> UAS pri miR-375/+ AL-RU* | 57 (100) | 27 | <0.0001 | 192.8 |
| *FB GS> UAS pri miR-375/+ DR-RU* | 162 (97) | 84 |  |  |
| *FB GS> UAS pri miR-375/+ AL+RU* | 48 (96) | 24 | <0.0001 | 113 |
| *FB GS> UAS pri miR-375/+DR+RU* | 111 (93) | 66 |  |  |
| *FB GS> UAS pri miR-375/+ AL-RU* | 57 (100) | 27 | 0.0214 | 28.70 |
| *FB GS> UAS pri miR-375/+ AL+RU* | 48 (96) | 24 |  |  |
| *FB GS> UAS pri miR-375/+ DR-RU* | 162 (97) | 84 | <0.0001 | 18.63 |
| *FB GS> UAS pri miR-375/+DR+RU* | 111 (93) | 66 |  |  |
| Experiment 2 |  |  |  |  |
| *FB GS> UAS pri miR-375/+ AL-RU* | 60 (96) | 27 | <0.0001 | 148.50 |
| *FB GS> UAS pri miR-375/+ DR-RU* | 141 (94) | 84 |  |  |
| *FB GS> UAS pri miR-375/+ AL+RU* | 72 (88) | 30 | <0.0001 | 85.20 |
| *FB GS> UAS pri miR-375/+DR+RU* | 111 (83) | 63 |  |  |
| *FB GS> UAS pri miR-375/+ AL-RU* | 60 (96) | 27 | 0.0028 | 8.930 |
| *FB GS> UAS pri miR-375/+ AL+RU* | 72 (88) | 30 |  |  |
| *FB GS> UAS pri miR-375/+ DR-RU* | 141 (94) | 84 | <0.0001 | 20.19 |
| *FB GS> UAS pri miR-375/+ DR+RU* | 111 (83) | 63 |  |  |
| Experiment 1 |  |  |  |  |
| *Elav GS> UAS pri miR-375/+ AL-RU* | 136 (160) | 36 | 0.9640 | 0.002 |
| *Elav GS> UAS pri miR-375/+ AL+RU* | 102 (144) | 34 |  |  |
| *Elav GS> UAS pri miR-375/+ DR-RU* | 192 (134) | 83 | 0.0157 | 5.836 |
| *Elav GS> UAS pri miR-375/+ DR+RU* | 174(134) | 71 |  |  |
| *Elav GS> UAS pri miR-375/+ AL-RU* | 136(160) | 36 | <0.0001 | 164 |
| *Elav GS> UAS pri miR-375/+ DR-RU* | 192(134) | 83 |  |  |
| *Elav GS> UAS pri miR-375/+ AL+RU* | 102 (144) | 34 | <0.0001 | 121.1 |
| *Elav GS> UAS pri miR-375/+ DR+RU* | 174(134) | 71 |  |  |
| Experiment 2 |  |  |  |  |
| *Elav GS> UAS pri miR-375/+ AL-RU* | 108 (160) | 36 | 0.5451 | 0.3661 |
| *Elav GS> UAS pri miR-375/+ AL+RU* | 108 (148) | 34 |  |  |
| *Elav GS> UAS pri miR-375/+ DR-RU* | 194 (131) | 86 | 0.0355 | 4.423 |
| *Elav GS> UAS pri miR-375/+ DR+RU* | 174 (133) | 74 |  |  |
| *Elav GS> UAS pri miR-375/+ AL-RU* | 108 (160) | 36 | <0.0001 | 187.9 |
| *Elav GS> UAS pri miR-375/+ DR-RU* | 194 (131) | 86 |  |  |
| *Elav GS> UAS pri miR-375/+ AL+RU* | 108 (148) | 34 | <0.0001 | 138.2 |
| *Elav GS> UAS pri miR-375/+ DR+RU* | 174 (133) | 74 |  |  |
| Experiment 1 (Supplementary) |  |  |  |  |
| *TiGS> UAS pri miR-375 AL-RU* | 90 (86) | 42 | <0.0001 | 31.24 |
| *TiGS> UAS pri miR-375 DR-RU* | 117 (109) | 66 |  |  |
| *TiGS> UAS pri miR-375 AL+RU* | 66 (97) | 24 | <0.0001 | 82.35 |
| *TiGS> UAS pri miR-375 DR +RU* | 93 (101) | 51 |  |  |
| *TiGS> UAS pri miR-375 AL-RU* | 90 (86) | 42 | <0.0001 | 35.08 |
| *TiGS> UAS pri miR-375 AL+RU* | 66 (97) | 24 |  |  |
| *TiGS> UAS pri miR-375 DR-RU* | 117 (109) | 66 | 0.0097 | 6.687 |
| *TiGS> UAS pri miR-375 DR +RU* | 93 (101) | 51 |  |  |
| Experiment 2 (Figure 3) |  |  |  |  |
| *TiGS> UAS pri miR-375 AL-RU* | 90 (72) | 42 | <0.0001 | 15.66 |
| *TiGS> UAS pri miR-375 DR-RU* | 114 (86) | 66 |  |  |
| *TiGS> UAS pri miR-375 AL+RU* | 66 (108) | 30 | <0.0001 | 50.99 |
| *TiGS> UAS pri miR-375 DR +RU* | 93 (97) | 48 |  |  |
| *TiGS> UAS pri miR-375 AL-RU* | 90 (72) | 42 | <0.0001 | 35.64 |
| *TiGS> UAS pri miR-375 AL+RU* | 66 (108) | 30 |  |  |
| *TiGS> UAS pri miR-375 DR-RU* | 114 (86) | 66 | 0.0006 | 11.89 |
| *TiGS> UAS pri miR-375 DR +RU* | 93 (97) | 48 |  |  |
| Experiment 1 |  |  |  |  |
| *Actin GS> UAS miR-375sp/+; UAS miR-375sp/+ AL-RU* | 74 (98) | 38 | 0.0510 | 163.7 |
| *Actin GS> UAS miR-375sp/+; UAS miR-375sp/+ DR-RU* | 74 (102) | 72 |  |  |
| *Actin GS> UAS miR-375sp/+; UAS miR-375sp/+ AL+RU* | 70 (110) | 42 | <0.0001 | 96.51 |
| *Actin GS> UAS miR-375sp/+; UAS miR-375sp/+ DR +RU* | 136 (92) | 72 |  |  |
| *Actin GS> UAS miR-375sp/+; UAS miR-375sp/+ AL-RU* | 74 (98) | 38 | <0.0001 | 29.67 |
| *Actin GS> UAS miR-375sp/+; UAS miR-375sp/+ AL+RU* | 70 (110) | 42 |  |  |
| *Actin GS> UAS miR-375sp/+; UAS miR-375sp/+ DR-RU* | 74 (102) | 72 | 0.4943 | 0.4672 |
| *Actin GS> UAS miR-375sp/+; UAS miR-375sp/+ DR +RU* | 136 (92) | 72 |  |  |
| Experiment 2 |  |  |  |  |
| *Actin GS> UAS miR-375sp/+; UAS miR-375sp/+ AL-RU* | 66 (97) | 38 | <0.0001 | 179.3 |
| *Actin GS> UAS miR-375sp/+; UAS miR-375sp/+ DR-RU* | 133 (102) | 42 |  |  |
| *Actin GS> UAS miR-375sp/+; UAS miR-375sp/+ AL+RU* | 72 (110) | 42 | <0.0001 | 96.34 |
| *Actin GS> UAS miR-375sp/+; UAS miR-375sp/+ DR +RU* | 136 (93) | 72 |  |  |
| *Actin GS> UAS miR-375sp/+; UAS miR-375sp/+ AL-RU* | 66 (97) | 38 | <0.0001 | 30.92 |
| *Actin GS> UAS miR-375sp/+; UAS miR-375sp/+ AL+RU* | 72 (110) | 42 |  |  |
| *Actin GS> UAS miR-375sp/+; UAS miR-375sp/+ DR-RU* | 133 (102) | 72 | 0.6111 | 0.2586 |
| *Actin GS> UAS miR-375sp/+; UAS miR-375sp/+ DR +RU* | 136 (93) | 72 |  |  |

\* For statistical comparison of survival curves, *p*-values and χ<sup>2</sup> were calculated with the log-rank test. *p*-Value calculated after applying Bonferroni correction.RU; RU-486, AL; ad libitum; DR, Dietary restriction.

**Table S7.** Lifespan analysis of strains used in Figure 3 and S4.

|  | **Lifespan (Days)** |  | **p value** | **χ<sup>2</sup>** |
| Experiment 1 | Maximum<br>(Number of flies) | Median |  |  |
|---|---|---|---|---|
| *FB GS> UAS tim AL-RU (BDSC 80686)* | 60 (168) | 20 | 0.0013 | 10.35 |
| *FB GS> UAS tim AL+RU* | 70 (152) | 26 |  |  |
| Experiment 2 |  |  |  |  |
| *FB GS> UAS tim AL-RU (BDSC 80686)* | 62 (169) | 22 | 0.0114 | 6.402 |
| *FB GS> UAS tim AL+RU* | 76 (161) | 26 |  |  |
| Experiment 1 |  |  |  |  |
| *3X ElavGS> UAS tim AL-RU (BDSC 80686)* | 50 (167) | 30 | 0.5675 | 0.3268 |
| *3X ElavGS> UAS tim AL+RU* | 56 (156) | 30 |  |  |
| Experiment 2 |  |  |  |  |
| *3X ElavGS> UAS tim AL-RU (BDSC 80686)* | 52 (160) | 30 | 0.4717 | 0.5180 |
| *3X ElavGS> UAS tim AL+RU* | 50 (160) | 30 |  |  |
| Experiment 1 |  |  |  |  |
| *3X ElavGS> UAS tim AL-RU (BDSC 80690)* | 48 (111) | 28 | 0.4786 | 0.5021 |
| *3X ElavGS> UAS tim AL+RU* | 52 (104) | 29 |  |  |
| Experiment 2 |  |  |  |  |
| *3X ElavGS> UAS tim AL-RU (BDSC 80690)* | 48 (108) | 26 | 0.1242 | 2.364 |
| *3X ElavGS> UAS tim AL+RU* | 52 (107) | 26 |  |  |
| Experiment 1 |  |  |  |  |
| *FB GS> UAS tim<sup>RNAi</sup> DR-RU* | 78 (109) | 62 | 0.0002 | 14.04 |
| *FB GS> UAS tim<sup>RNAi</sup> DR+RU* | 74 (117) | 50 |  |  |
| Experiment 2 |  |  |  |  |
| *FB GS> UAS tim<sup>RNAi</sup> DR-RU* | 80 (110) | 58 | 0.0002 | 13.61 |
| *FB GS> UAS tim<sup>RNAi</sup> DR+RU* | 72 (108) | 55 |  |  |
| Experiment 1 |  |  |  |  |
| *FB GS> UAS pri miR-375 (2)/+ AL-RU* | 62 (111) | 24 | <0.0001 | 33.88 |
| *FB GS> UAS pri miR-375 (2)/+ DR-RU* | 70 (112) | 42 |  |  |
| *FB GS> UAS pri miR-375 (2)/+ AL+RU* | 52 (103) | 24 | <0.0001 | 35.49 |
| *FB GS> UAS pri miR-375 (2)/+ DR+RU* | 66 (106) | 38 |  |  |
| *FB GS> UAS pri miR-375 (2)/+ AL-RU* | 62 (111) | 24 | 0.0214 | 5.294 |
| *FB GS> UAS pri miR-375 (2)/+ AL+RU* | 52 (103) | 24 |  |  |
| *FB GS> UAS pri miR-375 (2)/+ DR-RU* | 70 (112) | 42 | 0.0003 | 13.22 |
| *FB GS> UAS pri miR-375 (2)/+ DR+RU* | 66 (106) | 38 |  |  |
| Experiment 2 |  |  |  |  |
| *FB GS> UAS pri miR-375 (2)/+ AL-RU* | 62 (110) | 28 | <0.0001 | 31.54 |
| *FB GS> UAS pri miR-375 (2)/+ DR-RU* | 70 (107) | 40 |  |  |
| *FB GS> UAS pri miR-375 (2)/+ AL+RU* | 52 (107) | 28 | <0.0001 | 24.98 |
| *FB GS> UAS pri miR-375 (2)/+ DR+RU* | 66 (106) | 38 |  |  |
| *FB GS> UAS pri miR-375 (2)/+ AL-RU* | 62 (110) | 28 | 0.0065 | 7.414 |
| *FB GS> UAS pri miR-375 (2)/+ AL+RU* | 52 (107) | 28 |  |  |
| *FB GS> UAS pri miR-375 (2)/+ DR-RU* | 70 (107) | 40 | 0.0054 | 7.741 |
| *FB GS> UAS pri miR-375 (2)/+ DR+RU* | 66 (106) | 38 |  |  |
| Experiment 1 |  |  |  |  |
| *FB GS> +/+; UAS tim (2)/+ AL-RU* | 52 (155) | 26 | 0.0379 | 4.308 |
| *FB GS> +/+; UAS tim (2)/+ AL+RU* | 54 (157) | 28 |  |  |
| *FB GS> +/+; UAS tim (2)/+ DR-RU* | 80 (160) | 34 | 0.9887 | 0.0002 |
| *FB GS> +/+; UAS tim(2)/+ DR+RU* | 82 (160) | 36 |  |  |
| Experiment 2 |  |  |  |  |
| *FB GS> +/+; UAS tim(2)/+ AL-RU* | 50 (153) | 24 | 0.0118 | 6.340 |
| *FB GS> +/+; UAS tim(2)/+ AL+RU* | 52 (157) | 24 |  |  |
| *FB GS> +/+; UAS tim(2)/+ DR-RU* | 84 (159) | 34 | 0.2687 | 1.224 |
| *FB GS> +/+; UAS tim(2)/+ DR+RU* | 82 (162) | 34 |  |  |
| Experiment 1 |  |  |  |  |
| *FB GS> UAS miR-375/+; UAS tim(2)/+ DR-RU* | 74 (115) | 48 | 0.1025 | 2.667 |
| *FB GS> UAS miR-375/+; UAS tim(2)/+ DR+RU* | 74 (132) | 56 |  |  |
| Experiment 2 |  |  |  |  |
| *FB GS> UAS miR-375/+; UAS tim(2)/+ DR-RU* | 74 (111) | 46 | 0.0510 | 3.807 |
| *FB GS> UAS miR-375/+; UAS tim (2)/+ DR+RU* | 74 (113) | 56 |  |  |
| Experiment 1 |  |  |  |  |
| *FB GS> UAS miR-375SP/ UAS tim<sup>RNAi</sup>; UAS miR-375SP/+ AL-RU* | 66 (115) | 40 | 0.0823 | 3.018 |
| *FB GS> UAS miR-375SP/ UAS tim<sup>RNAi</sup>; UAS miR-375SP/+ AL+RU* | 62 (111) | 36 |  |  |
| Experiment 2 |  |  |  |  |
| *FB GS> UAS miR-375SP/ UAS tim<sup>RNAi</sup>; UAS miR-375SP/+ AL-RU* | 64 (110) | 42 | 0.0999 | 2.708 |
| *FB GS> UAS miR-375SP/ UAS tim<sup>RNAi</sup>; UAS miR-375SP/+ AL+RU* | 62 (110) | 37 |  |  |

\* For statistical comparison of survival curves, *p*-values and χ<sup>2</sup> were calculated with log rank test. *p*-Value calculated after applying Bonferroni correction.RU; RU-486, AL; ad libitum; DR, Dietary restriction.

**Table S8.** Lifespan analysis of strains used in Figure S5 and Figure 1.

| **Strains** | **Lifespan (Days)** |  | **p value** | **χ<sup>2</sup>** |
|  | Maximum<br>(Number of flies) | Median |  |  |
|---|---|---|---|---|
| Experiment 1 |  |  |  |  |
| *FBGS> UAS GlyS/+ AL-* | 50 (110) | 34 | 0.0657 | 3.388 |
| *FBGS> UAS GlyS/+ AL+* | 56 (110) | 33 |  |  |
| Experiment 2 |  |  |  |  |
| *FBGS> UAS GlyS/+ AL-* | 50 (109) | 30 | 0.0765 | 3.137 |
| *FBGS> UAS GlyS/+ AL+* | 56 (105) | 32 |  |  |
| Experiment 1 |  |  |  |  |
| *3X ElavGS> UAS GlyS/+ AL-* | 56 (108) | 28 | 0.2198 | 1.506 |
| *3X ElavGS> UAS GlyS/+ AL+* | 56 (110) | 34 |  |  |
| Experiment 2 |  |  |  |  |
| *3X ElavGS> UAS GlyS/+ AL-* | 56 (113) | 36 | 0.6291 | 0.233 |
| *3X ElavGS> UAS GlyS/+ AL+* | 56 (110) | 36 |  |  |
| Experiment 1 |  |  |  |  |
| *UAS GlyS/+ AL-* | 64 (137) | 44 | 0.5739 | 0.3162 |
| *UAS GlyS/+ AL+* | 64 (151) | 38 |  |  |
| Experiment 2 |  |  |  |  |
| *UAS GlyS/+ AL-* | 68 (152) | 38 | 0.0857 | 2.953 |
| *UAS GlyS/+ AL+* | 64 (135) | 40 |  |  |
| Experiment 1 |  |  |  |  |
| *MuGS/+ AL-* | 50 (100) | 32 | <0.0001 | 116.1 |
| *MuGS/+ DR-* | 70 (122) | 54 |  |  |
| *MuGS/+ AL+* | 46 (100) | 30 | <0.0001 | 75.61 |
| *MuGS/+ DR+* | 70 (100) | 50 |  |  |
| *MuGS/+ AL-* | 50 (100) | 32 | 0.4719 | 0.5174 |
| *MuGS/+ AL+* | 46 (100) | 30 |  |  |
| *MuGS/+ DR-* | 70 (122) | 54 | 0.5614 | 0.3373 |
| *MuGS/+ DR+* | 70 (100) | 50 |  |  |
| Experiment 2 |  |  |  |  |
| *MuGS/+ AL-* | 54 (100) | 32 | <0.0001 | 53.51 |
| *MuGS/+ DR-* | 74 (120) | 45 |  |  |
| *MuGS/+ AL+* | 48 (100) | 32 | <0.0001 | 42.96 |
| *MuGS/+ DR+* | 66 (125) | 48 |  |  |
| *MuGS/+ AL-* | 54 (100) | 32 | 0.4932 | 0.4695 |
| *MuGS/+ AL+* | 48 (100) | 32 |  |  |
| *MuGS/+ DR-* | 74 (120) | 45 | 0.9548 | 0.0032 |
| *MuGS/+ DR+* | 66 (125) | 48 |  |  |
| Experiment 1 |  |  |  |  |
| *+/+; UAS pri miR-375/+ AL-RU* | 72 (155) | 42 | 0.0693 | 3.299 |
| *+/+; UAS pri miR-375/+ AL+RU* | 80 (186) | 44 |  |  |
| *+/+; UAS pri miR-375/+ DR-RU* | 90 (170) | 54 | 0.2969 | 1.088 |
| *+/+; UAS pri miR-375/+ DR+RU* | 90 (195) | 48 |  |  |
| Experiment 2 |  |  |  |  |
| *+/+; UAS pri miR-375/+ AL-RU* | 76 (149) | 42 | 0.0213 | 5.301 |
| *+/+; UAS pri miR-375/+ AL+RU* | 84 (175) | 44 |  |  |
| *+/+; UAS pri miR-375/+ DR-RU* | 100 (149) | 54 | 0.3561 | 0.8514 |
| *+/+; UAS pri miR-375/+ DR+RU* | 102 (185) | 48 |  |  |

\* For statistical comparison of survival curves, *p*-values and c<sup>2</sup> were calculated with log rank test. *p*-Value calculated after applying Bonferroni correction.RU; RU-486, AL; ad libitum; DR, Dietary restriction.

**Fig. S1.**
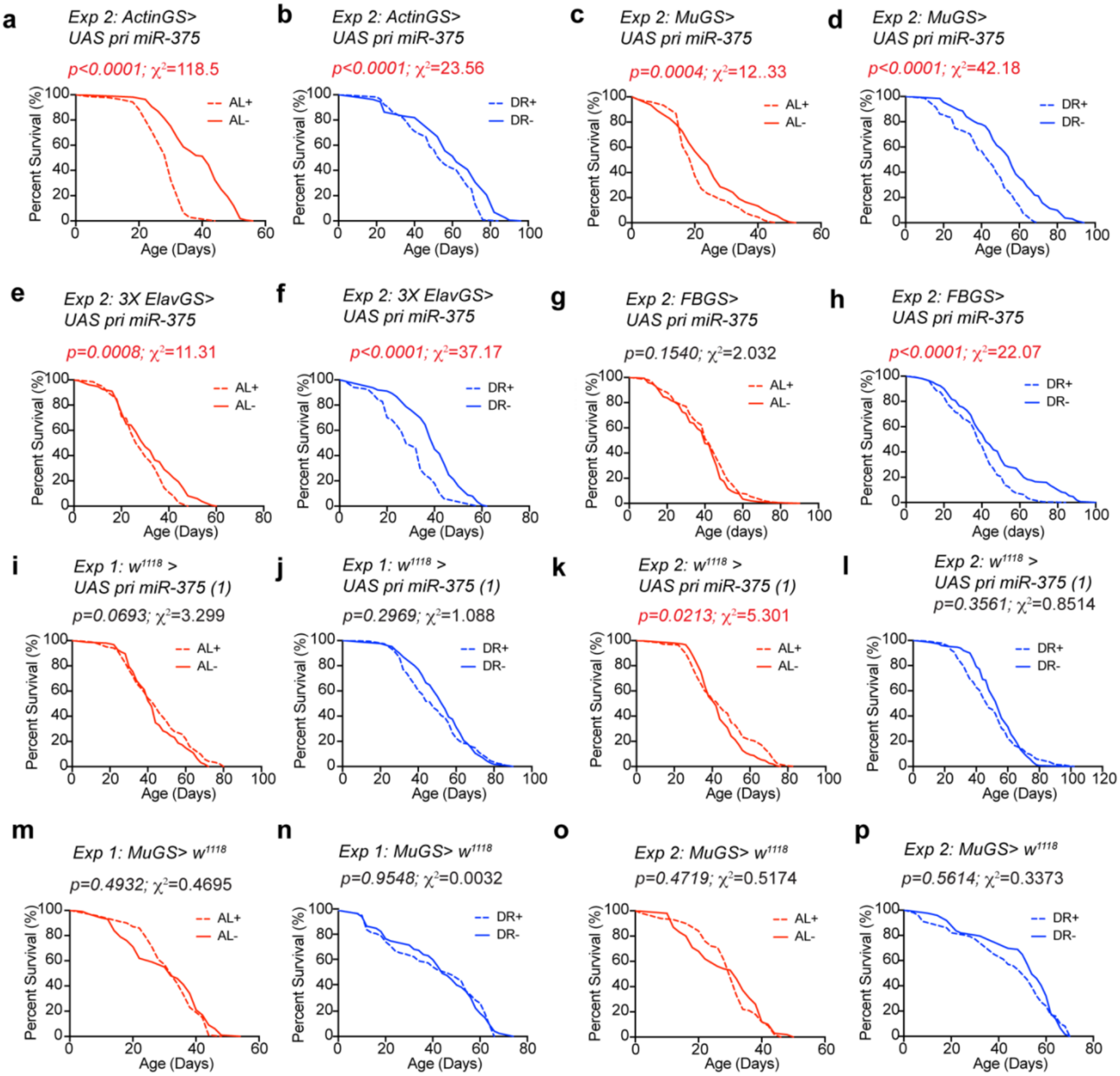
Lifespan analysis of strains used in Figure 1 (second biological replicate) and the controls. **(a–b)** Lifespan analysis of *Actin GS> UAS pri-miR-375* in the presence of RU-486 (dotted red or blue lines) or absence of RU-486 (red or blue solid lines) of flies that were fed an AL (red) or DR (blue) diet (second replicate). Flies that overexpress miR-375 displayed a significantly reduced lifespan under both AL and DR conditions. **(c–d)** Muscle-tissue specific overexpression of miR-375 (*MuGS> UAS pri-miR-375)* decreased survivability significantly. The p-values and ꭓ^2^-values indicate that lifespan decreases more under DR conditions. **(e–f)** Conditional adult-specific ectopic overexpression of miR-375 in neurons reduces lifespan under DR conditions. *3X ElavGS >UAS pri miR-375* flies display a significantly reduced lifespan in the presence of RU-486 under DR conditions (dotted blue line). **(g–h)** Conditional adult-specific ectopic overexpression of miR-375 in adult fat tissue reduces lifespan under DR conditions. *FBGS>UAS pri miR-375* displayed a significantly dampened DR-dependent increase in lifespan in the presence of RU-486 (blue dotted line). **(i–l)** To examine the effect of RU in flies expressing the *UAS pri-miR-375* transgene, we crossed *w^1118^* flies to UAS pri-miR-375 flies and analyzed the lifespan of AL- and DR-fed F_1_ progeny in the presence of RU-486 or solvent. RU-486 did not significantly alter lifespan under DR conditions. Under AL conditions, one experiment indicated an increase in lifespan. **(m–p)** To examine the effect of RU in flies expressing the *MuGS* transgene, we crossed *w^1118^* flies to Mu GS flies and analyzed the lifespan of AL- and DR-fed F_1_ progeny in the presence of RU-486 or solvent. RU-486 did not significantly alter lifespan under both AL and DR conditions. (see Table S4 for number of flies and median and maximum lifespan). For statistical comparison of survival curves, p values and ꭓ^2^ values were calculated with the log-rank test. Genotypes of strains used in this figure, **(a–b)** *ActinGS> UAS pri miR-375: w[*]; P{Act5C(-FRT)GAL4.Switch.PR}255B; P{y[+t7.7] w[+mC]=UAS-mir-375.S}attP2/+ ;* **(c–d)** *MuGS>UAS pri miR-375: w[*]; +/+; P{y[+t7.7] w[+mC]=UAS-mir-375.S}attP2/ P{w[+mW.hs]=Switch2}GSG10278-1;* **(e–f)** *3X ElavGS >UAS Pri-miR-375: P{elav-Switch.O}GS-1A / +; P{elav-Switch.O}GS-3A, P{elav-Switch.O} GSG301/ P{y[+t7.7] w[+mC]=UAS-mir-375.S}attP2;* **(g–h)** *FBGS >UAS pri-miR-375: w^1118^; P {w [+mW.hs]=Switch1}106/+; P{y[+t7.7] w[+mC]=UAS-mir-375.S}attP2}/+*; **(i–l)** *w^1118^ >UAS pri-miR-375: w^1118^; +/+; P{y[+t7.7] w[+mC]=UAS-mir-375.S}attP2}/+*; **(m–p)** *w^1118^ > MuGS: w[*]; +/+; P{w[+mW.hs] =Switch2}GSG10278-1/+*.

**Fig. S2.**
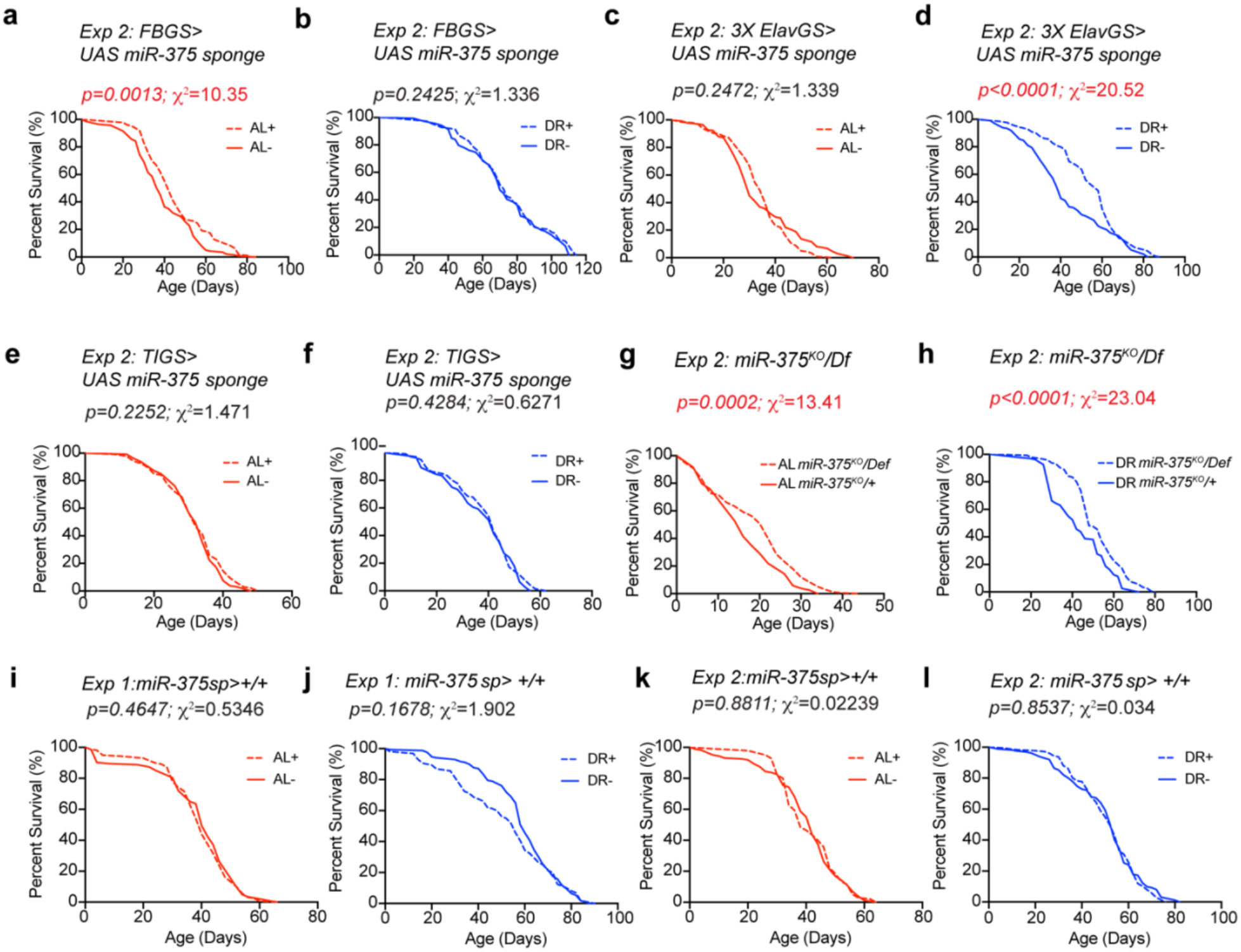
Lifespan analysis of miR-375 sponge lines and controls of strains used in Figure 2. **(a–b)** *FBGS > UAS miR-375SP* flies display a statistically significant increase in lifespan under AL conditions (compare red solid and red dashed lines) and no change under DR conditions (compare blue solid and blue dashed lines) (see Table S4 for number of flies and median and maximum lifespan). **(c–d)** Overexpression of miR-375SP in adult neurons (*3X ElavGS > UAS miR-375SP*) increased lifespan under DR conditions, and no effect was observed under AL conditions. **(e–f)** Overexpression of miR-375SP in adult intestinal tissue (*TiGS > UAS miR-375SP*) did not alter lifespan under either AL or DR conditions. **(g–h)** miR-375 null mutants display a significant increase in lifespan upon exposure to both AL and DR diets. **(i–l)** Effect of genetic background and/or RU-486 in the *UAS miR-375SP* line used for analysis in Fig. 2. *UAS miR-375sp/+* flies that were fed an RU-486 diet do not show any significant difference in lifespan as compared to the flies that were fed a solvent diet under both AL (red dash versus red solid line) (i,k) and DR (blue dash versus blue solid line) conditions (j, l). For statistical comparison of survival curves, p values and χ^2^ were calculated with the log-rank test. p values and χ^2^ values are indicated in the figure panel. (see Table S5 for number of flies and median and maximum lifespan). Genotypes of strains used in this figure **(a–b)** *FBGS> UAS miR-375SP: w^1118^; P {w [+mW.hs]=Switch1}106/ P{y[+t7.7] w[+mC]=UAS-mCherry.mir-375.sponge.V2}attP40; P{y[+t7.7] w[+mC]=UAS-mCherry.mir-375.sponge.V2}attP2/+;* **(c–d)** *3X ElavGS >UAS miR-375SP: P{elav-Switch.O}GS-1A / P{y[+t7.7] w[+mC]=UAS-mCherry.mir-375.sponge.V2}attP40; P{elav-Switch.O}GS-3A, P{elav-Switch.O} GSG301/ P{y[+t7.7] w[+mC]=UAS-mCherry.mir-375.sponge.V2}attP2;* (e–f) *TiGS >UAS miR-375SP: w*; +/+; [P{Switch}TIGS-2] / P{y[+t7.7] w[+mC]=UAS-mCherry.mir-375.sponge.V2}attP40; P{y[+t7.7] w[+mC]=UAS-mCherry.mir-375.sponge.V2}attP2/+;* (g–h) *miR-375^KO^/Def: w[*]; TI{w[+mW.hs]= GAL4}mir-375[KO]/Df(2L)ED105, P{w[+mW.Scer\FRT.hs3]=3’.RS5+3.3’}ED105 and miR-375^KO^/+: w[*]; TI{w[+mW.hs]=GAL4}mir-375[KO]/+];* **(e–f)** *TiGS >UAS miR-375SP: w*; +/+; [P{Switch}TIGS-2] / P{y[+t7.7] w[+mC]=UAS-mCherry.mir-375.sponge.V2}attP40; P{y[+t7.7] w[+mC]=UAS-mCherry.mir-375.sponge.V2}attP2/+;* **(g–h)** *miR-375^KO^/Def: w[*]; TI{w[+mW.hs]= GAL4}mir-375[KO]/Df(2L)ED105, P{w[+mW.Scer\FRT.hs3]=3’.RS5+3.3’}ED105 and miR-375^KO^/+: w[*]; TI{w[+mW.hs]=GAL4}mir-375[KO]/+];* **(i–l)** *w^1118^; P{y[+t7.7] w[+mC]=UAS-mCherry.mir-375.sponge.V2}attP40/+; P{y[+t7.7] w[+mC]=UAS-mCherry.mir-375.sponge.V2}attP2/+*.

**Figure S3.**
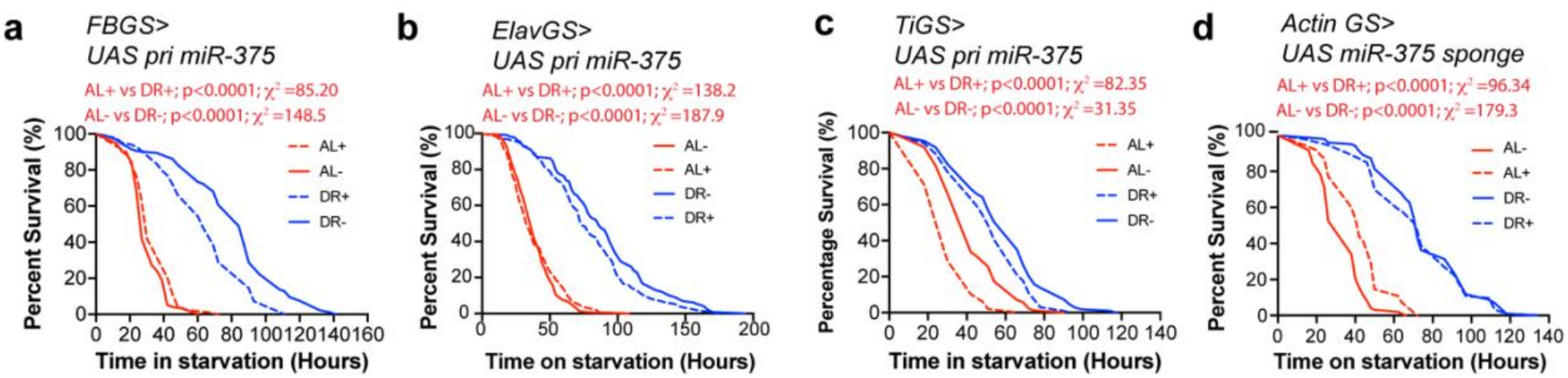
miR-375 dosage modulates resistance to starvation in a DR-dependent manner. **(a–c)** Survivability of *FB GS>UAS pri-miR-375* (a*), 3XElavGS>UAS pri-miR-375* (b), and *TiGS>UAS pri-miR-375* (c) flies during starvation. Flies were fed an AL or DR diet for 20 days, then transferred to starvation medium, and survivability was measured. **(a–b)** Overexpression of miR-375 in adult fat tissue and adult neurons resulted in a greater decrease in lifespan of flies that were fed a DR diet as compared to the AL diet (Median lifespan of *FBGS > UAS pri-miR-375* in: AL- is 27 hours; AL + is 30 hours: DR- is 84 hours and DR + is 63 hours; Median lifespan of *3X ElavGS > UAS pri-miR-375* in: AL- is 36 hours; AL + is 34 hours: DR- is 83 hours and DR + is 71 hours). **(c)** Overexpression of miR-375 in the adult gut led to a greater decrease in lifespan of flies that were fed an AL diet compared to flies that were fed a DR diet (Median lifespan of *TiGS > UAS pri-miR-375* in: AL- is 42 hours; AL + is 24 hours; DR- is 66 hours and DR + is 51 hours). **(d)** Functional depletion of miR-375 ubiquitously led to increased resistance to starvation in AL conditions and no effect upon DR (*ActinGS> UAS miR-375_sp_* in: AL- is 38 hours; AL + is 42 hours; DR- is 72 hours and DR + is 72 hours). For statistical comparison of survival curves, p values and χ^2^ were calculated with the log-rank test and are indicated in the figure panel. (see Table S6 for number of flies and median and maximum lifespan). Genotypes of strains used in this figure **(a)** *FBGS >UAS pri-miR-375: w^1118^; P {w [+mW.hs]=Switch1}106/+; P{y[+t7.7] w[+mC]=UAS-mir-375.S}attP2}/+;* **(b)** *3X ElavGS >UAS pri-miR-375: P{elav-Switch.O}GS-1A / +; P{elav-Switch.O}GS-3A, P{elav-Switch.O} GSG301/ P{y[+t7.7] w[+mC]=UAS-mir-375.S}attP2;* **(c)** *TiGS >UAS miR-pri-miR-375: w*; +/+; [P{Switch}TIGS-2] / P{y[+t7.7] w[+mC]=UAS-mir-375.S}attP2};* **(d)** *ActinGS> UAS miR-375^sp^: w[*]; P{Act5C( FRT) GAL4.Switch.PR} 255B/P {y[+t7.7]w [+mC]=UAS-mCherry.miR-375.sponge.V2} attP40; P{y[+t7.7] w[+mC]=UAS-mCherry.mir-375.sponge.V2} attP2.*

**Fig. S4.**
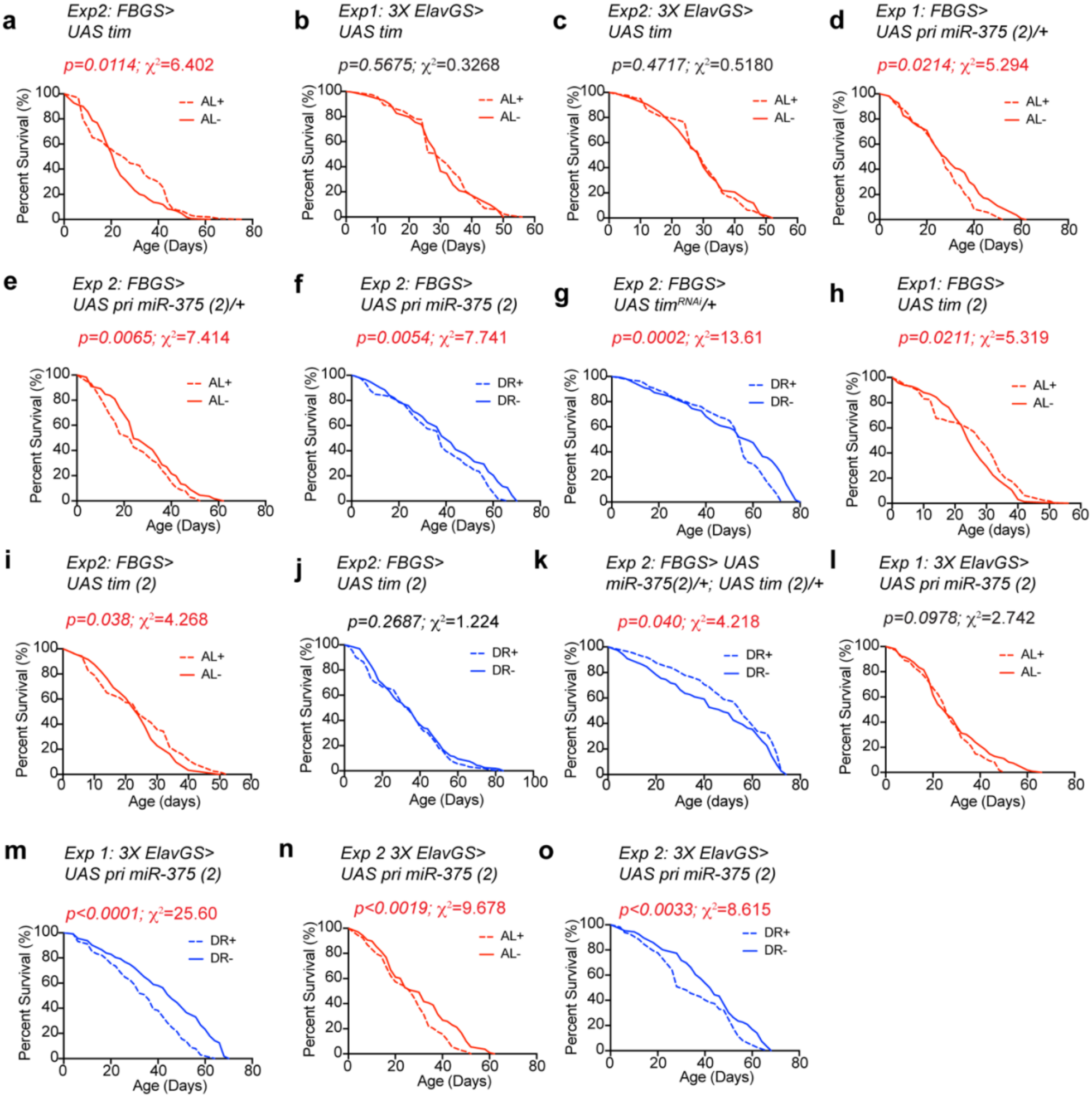
Lifespan analysis of strains used in Figure 3 (second biological replicate) and the controls. **(a)** Overexpression of timeless in the adult fat tissue led to a significant increase in lifespan of flies that were fed an AL diet (Median lifespan: AL- is 22 days; AL + is 26 days). **(b–c)** Overexpression of timeless in adult neurons did not alter the lifespan of flies that were fed an AL diet. **(d–f)** Overexpression of miR-375 (second chromosome insertion line) reduces lifespan under both AL and DR conditions, with a greater decrease seen upon DR. **(g)** Knockdown of timeless in adult fat tissue leads to a significant decrease in DR-dependent lifespan extension that is consistent with increased dosage of miR-375 (Median lifespan: AL- is 22 days; AL + is 26 days). **(h–j)** Overexpression of timeless (insertion of transgene in Chromosome 3) in adult fat tissue significantly increased lifespan in flies fed an AL diet, with no significant difference in flies fed a DR diet. **(k)** Overexpression of timeless rescues the miR-375 (transgene inserted in Chromosome 2) overexpression phenotype (compare f with k). (**l–o)** Overexpression of miR-375 (transgene inserted in Chromosome 2) in adult neurons decreases lifespan under a DR diet. For statistical comparison of survival curves, p values and χ^2^ were calculated with the log-rank test and are indicated in the figure panel (see Table S7 for number of flies and median and maximum lifespan). Genotypes of strains used in this figure: **(a)** *FBGS>UAS tim (1): w^1118^; P {w [+mW.hs] =Switch1}106/ P{w[+mC]=UAS-tim.Y}2-1;* **(b–c)** *3X ElavGS >UAS tim: P{elav-Switch.O} GS-1A / P{w[+mC]=UAS-tim.Y}2-1; P{elav-Switch.O}GS-3A, P{elav-Switch.O} GSG301/ +;* **(d–f)** *FBGS>UAS pri miR-375 (2): w^1118^; P {w [+mW.hs] =Switch1}106/ P{y[+t7.7] w[+mC]=UAS-mir-375.S}attP16;* **(g)** *FBGS> UAS tim^RNAi^: w^1118^; P {w [+mW.hs] =Switch1}106/ P{y[+t7.7] v[+t1.8]= TRiP.HMS02031}attP40;* **(i–k)** *FBGS>UAS tim (2): w^1118^; P {w [+mW.hs] =Switch1}106/ P{w[+mC]=UAS-tim.Y}2-1;* **(l)** *FBGS> UAS miR-375(2)/+; UAS tim(2): w^1118^; P {w [+mW.hs] =Switch1}106/ P{y[+t7.7] w[+mC]=UAS-mir-375.S}attP16; M{w[+mC]=UAS-tim.s}ZH-86Fb/+;* **(m–p)** *3X Elav GS> UAS pri miR-125 (2): P{elav-Switch.O}GS −1A/ P{y[+t7.7] w[+mC]=UAS-mir-375.S}attP2}; P{elav-Switch.O}GS-3A, P{elav-Switch.O} GSG301*.

**Fig. S5.**
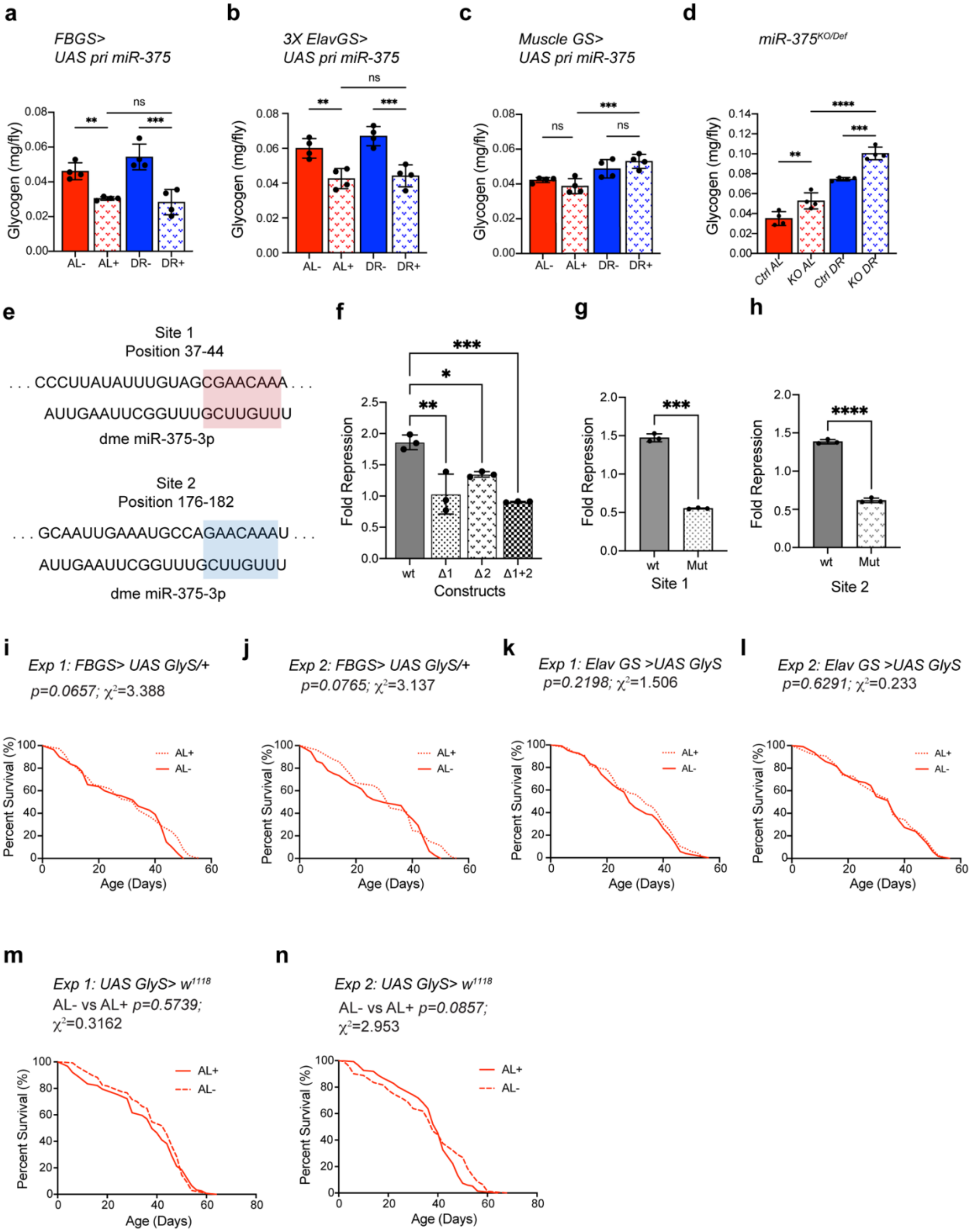
*Glycogen Synthase* (*GlyS*) is a conserved downstream effector of miR-375 but does not play a role in DR-dependent lifespan extension. **(a–d)** Quantitation of glycogen levels in *FB GS> UAS pri-miR-375*, *3X ElavGS >UAS pri miR-375, MuGS> UAS pri-miR-375 and mir-375^KO^/Df* flies that were fed an AL ± RU-486 (Red bars) or DR ± RU-486 (Blue bars) diet for 20 days. Bars represent mean ± SD, n = 4; p-values were calculated using a one-way ANOVA test. The glycogen values were normalized to the number of flies. Overexpression of miR-375 in adult fat tissue and adult neurons significantly decreased glycogen levels in both AL (compare the red patterned bar with the red solid bar) and DR (compare the blue patterned bar with the blue solid bar). However, the decrease was greater under DR. Consistent with the overexpression data, stored glycogen in miR-375 null mutants is significantly higher than in controls. However, the difference under DR conditions is greater than in AL conditions. **(e)** Predicted miR-375 binding sites in the 3’UTR of Glycogen synthase. **(f–h)** Fold repression of luciferase activity in lysates of Kc167 cells transfected with plasmids containing the 3’UTR of GlyS mRNA with wild-type and mutant sites **(f)** or the individual wild-type and mutant site 1 **(g)** and wild-type and mutant site 2 **(h)**. Kc167 cells were transfected with Luciferase reporter plasmids (3’UTR wt, mut 1, and/or mut 2) and a miR-375-expressing plasmid, and fold repression was calculated by normalizing to the empty plasmid. Fold repression was calculated for both wild-type and mutant constructs. Data are shown as mean ± SD with individual values. \**p* < 0.05, \*\**p* < 0.01, \*\*\**p* < 0.001, *n* = 3 replicates. **(i–l)** Overexpression of GlyS in adult fat tissue or adult neurons does not increase lifespan under AL conditions. **(m–n)** Effect of RU-486 on lifespan of *UAS GlyS X w^1118^* flies. Crosses were established between *UAS GlyS* and *w^1118^* and the progeny were sorted into two groups (AL- and AL+). Median lifespan in AL- is 44 and 38 days; AL + is 40 and 38 days, respectively. For statistical comparison of survival curves, p values and X^2^ were calculated with the log-rank test (see Table S7 for number of flies and median and maximum lifespan). Genotypes used in this figure: **(a)** *FBGS >UAS pri-miR-375: w^1118^; P {w [+mW.hs]=Switch1}106/+; P{y[+t7.7] w[+mC]=UAS-mir-375.S}attP2}/+*; **(b)** *3X ElavGS >UAS Pri-miR-375: P{elav-Switch.O}GS-1A / +; P{elav-Switch.O}GS-3A, P{elav-Switch.O} GSG301/ P{y[+t7.7] w[+mC]=UAS-mir-375.S}attP2;* **(c)** *MuGS>UAS pri miR-375: P{y[+t7.7] w[+mC]=UAS-mir-375.S}attP2/+;* **(d)** *miR-375^KO^/Def: w[*]; TI{w[+mW.hs]= GAL4}mir-375[KO]/Df(2L)ED105, P{w [+mW.Scer\FRT.hs3] =3’.RS5+3.3’} ED105*; **(i–j)** *w^118^>UAS GlyS: w^1118^; +; P{UAS-hMGS.wt} / +*.

## Notes

### Competing Interest Statement

The authors have declared no competing interest.

### Summary of Updates

We edited the text, the panels in Figure 1, and Supplementary Table 1 to further clarify the data. I also made minor edits to the Methods section.

